# Infectious mononucleosis shapes distinct EBV-specific antibody profiles and co-recognition of human peptides sharing sequence homology

**DOI:** 10.64898/2026.12.08.771982

**Authors:** Krishna Kumar Ganta, Margaret McManus, Sumana Chandramouli, Robert Paris, Dicle Yalcin, Ryan McNamara, Katherine Luzuriaga

## Abstract

Epstein-Barr virus (EBV) infection and symptomatic primary EBV infection (infectious mononucleosis; IM) are strongly linked to autoimmune diseases. Molecular mimicry is proposed as a contributing mechanism based on the detection of a limited set of antibodies cross-reactive to EBV and human proteins that share sequence homology. We previously reported the detection of antibodies cross-reactive to EBNA1 and human a-crystlalline-beta (CRYAB) in individuals recovering from IM. To better examine the frequency, specificities, and timing of potential cross-reactive antibody responses generated in IM, we used peptidome phage immunoprecipitation sequencing (PhIP-seq) to simultaneously examine antibody responses to 2,263 EBV-derived peptides and 259,345 human-derived peptides in plasma samples obtained from individuals at presentation with acute IM and 1 year post IM (n=67); EBV-seropositive individuals with (n=20) or without (n=30) a prior history of IM and EBV-seronegative individuals served as controls (n=10).

EBV-specific antibody responses in acute IM primarily focused on lytic and structural antigens. By one year post-IM, antibody responses focused on latent antigens, including EBNA1 and EBNA4. The breadth and specificities of EBV-specific antibody responses one year post-IM were similar to those of seropositive individuals with a history of IM. EBV-specific antibody responses in seropositive individuals without a history of IM were less broad and focused on different antigens than those in IM individuals 1 year post-IM or EBV seropositive individuals with a prior history of IM. Co-recognition of EBV and human peptides sharing sequence homology was detected at one year following IM and in EBV seropositive individuals;several of these peptides have been reported as targets of antibody responses in individuals with prodromal or established autoimmune disorders.

In summary, using high-throughput phage display platforms that enabled epitope-level profiling of antibody responses to the entire EBV and human proteomes, we defined the evolution of EBV-specific antibody responses and identified a panel of EBV-human peptide pairs that share sequence homology and that were co-recognized by antibodies in the plasma of young adults recovering from IM. Our results demonstrate that IM shapes an antibody repertoire that targets EBV as well as human peptides, potentially contributing to the subsequent development of autoimmune diseases.

## Introduction

Epstein–Barr virus (EBV) infects and persists in more than 95% of the world’s population by adulthood. While primary EBV infection in early childhood is usually asymptomatic or mild, infection during adolescence or young adulthood commonly manifests as Infectious Mononucleosis (IM), a syndrome characterized by fever, pharyngitis, lymphadenopathy, and fatigue^1^.

EBV infection, and IM in particular, are increasingly linked to autoimmune diseases, including multiple sclerosis (MS)^2–5^, systemic lupus^6–8^, and primary sclerosing cholangitis^2,9^. For example, virtually all individuals with MS are EBV seropositive; a recent large-scale study^5^ showed that young adults who experience EBV seroconversion have more than a 30-fold higher risk of developing MS later in life. While the mechanisms linking EBV infection to autoimmune disorders are not clear, several lines of evidence implicate a role for B cells and antibodies. First, oligoclonal bands in the cerebrospinal fluid are a hallmark of MS. Secondly, the success of B cell depletion therapies highlights a potential contributory role of B cells and antibody responses^10,11^. Finally, high titers of antibodies to the EBV EBNA1 protein that cross-react with GlialCAM^12^, anoctamin-2 (ANO2)^13^, or α-crystallin B (CRYAB)^14^ peptides that share sequence homology precede MS onset and correlate with future disease risk^5,15^, particularly in individuals with a history of IM and who carry the Human Leukocyte Antigen (HLA) Class II DRB1*15:01 allele ^16^. Molecular mimicry is thus a leading, though not exclusive, mechanism through which antibodies elicited to EBV infection cross-react with neural targets, driving neuroinflammation, CNS injury, and clinical MS.^12–14,17,18^.

We have previously reported the detection of persistent antibodies cross-reactive to EBNA1 and CRYAB in IM^19^. In this study, we simultaneously evaluated the development of antibodies to EBV and human proteins in acute IM and one year following IM using high-throughput phage immunoprecipitation sequencing (PhIP-Seq) platforms that profile antibody binding to overlapping peptides spanning the EBV genome^20^ as well as overlapping human-derived peptides^21,22^. This approach enables peptide-level mapping of antibody responses to EBV and human peptides without prior selection of candidate antigens, allowing longitudinal assessment of which antibody responses are detected during acute infection, how they evolve during recovery, and which persist into convalescence.

We found broad antibody recognition of EBV peptides in IM individuals and in those with a history of IM whereas EBV-seropositive individuals without a history of IM showed a more restricted EBV peptide-specific antibody repertoire. Parallel assays identified antibody co-recognition of a limited subset of human peptides that share sequence homology with EBV peptides and that were preferentially recognized in individuals who experienced IM. Our results demonstrate that symptomatic primary EBV infection (IM) shapes an antibody repertoire that includes responses to EBV as well as human peptides, potentially contributing to the subsequent development of autoimmune diseases.

## Methods

### Study cohort

The study cohort was comprised of individuals presenting with acute infectious mononucleosis (IM) with paired acute and 1-year samples available for longitudinal analysis (n = 67), EBV-seropositive individuals with (SP Hx, n = 20) or without a self-reported history of IM (SP NoHx, n = 30), and EBV-seronegative controls (n = 10). A diagnosis of IM was made in individuals presenting with clinical symptoms compatible with IM and a positive heterophile antibody test (Monospot) through confirmatory EBV serologies (IgM with or without IgG antibodies to EBV viral capsid antigen). EBV-seropositive controls had detectable plasma IgG to the EBV viral capsid antigen, and were stratified according to self-reported history of IM. EBV-seronegative individuals lacked any EBV-specific antibodies.

## Ethical considerations

This project was approved by the Institutional Review Boards (IRBs) at UMass Chan Medical School and Massachusetts General Hospital. Written informed consent was obtained from all participants.

## Phage Library

Phage Immunoprecipitation Sequencing (PhIP-Seq) was performed to profile antibody binding at peptide resolution using limited plasma volumes. VirScan, a phage display library composed of overlapping 56–amino-acid peptides (2,263 EBV peptides; 115,753 total peptides) tiled across proteins from a broad range of human-infecting viruses was employed with PhIP-seq, enabling high-throughput mapping of antiviral antibody binding at peptide resolution^5,20,23–25^.

To assess host-directed antibody reactivity, antibody binding was also profiled using PhIP-Seq with a synthetic human peptidome library (HuScan, 259,345 peptides)^21,26^. This library consisted of overlapping 90–amino-acid peptides with 45–amino-acid overlap, tiled across annotated human proteins, enabling unbiased, high-throughput detection of antibody reactivity to self-derived peptide epitopes.

## Phage library Expansion

The T7 peptide phage display library was amplified using the plate lysate amplification method to preserve representation of library clones and minimize competition between phage variants. A fresh colony of E. coli BLT5403 was streaked on LB agar containing ampicillin (50 μg/mL) and incubated overnight at 37°C. A 5 mL starter culture was then grown overnight in M9LB medium supplemented with carbenicillin (50 μg/mL). The following day, 300 mL of BLT5403 culture was inoculated from the overnight culture and grown in M9LB containing carbenicillin (50 μg/mL) to an OD₆₀₀ ≈ 1.0.

Cells were pelleted by centrifugation at 4500 rpm for 10 minutes and resuspended in M9LB medium. For infection, 5 × 10⁶ plaque-forming units (PFU) of the T7 peptide library were mixed with BLT5403 cells and aliquoted into sterile tubes. Molten top agar (LB containing agarose, M9 salts, glucose, and MgSO₄) maintained at ∼55°C was added to each tube, mixed gently, and immediately poured onto pre-warmed 150 mm LB/carbenicillin plates to form an overlay. Plates were incubated at 37°C until complete lysis of the bacterial lawn, typically 3–4 hours. Phage particles were recovered by covering each plate with 10 mL phage extraction buffer (20 mM Tris-HCl, 100 mM NaCl, 6 mM MgSO₄, pH 8.0) and incubating on a rocking platform at 4°C overnight.

The extraction buffer containing phage particles was collected from each plate and pooled. Lysates were clarified by addition of chloroform (0.5 mL per 50 mL lysate) followed by centrifugation at 4500 rpm (∼3,200 × g) for 15 minutes. The clarified supernatant containing phage particles was transferred to sterile tubes and centrifuged again to remove residual debris. Expanded phage libraries were supplemented with DMSO to a final concentration of 10%, aliquoted, snap-frozen in liquid nitrogen, and stored at −80°C.

## Phage Titer Determination

Phage titers were determined by plaque assay using BLT5403 host cells. BLT5403 cultures were grown to OD₆₀₀ ≈ 0.5 and used for infection. Serial dilutions of phage lysate were prepared in LB medium, and 100 μL of each dilution was mixed with host cells and molten top agar. The mixture was poured onto pre-warmed LB agar plates containing antibiotic kanamycin and chloramphenicol (50 µg/mL each) and allowed to solidify. Plates were incubated at 37°C for 4 hours or overnight at room temperature. Plaques were counted and titers were calculated as plaque-forming units (PFU) per milliliter.

## Phage Immunoprecipitation Sequencing (PhIP-Seq)

Prior to immunoprecipitation, 96-well deep-well plates were blocked overnight at 4 °C with 1 mL of 3% BSA in TBST (0.01 M Tris pH 7.4, 0.15 M NaCl, 0.1% Tween-20) to minimize nonspecific binding. The T7 phage display library was diluted in phage extraction buffer (20 mM Tris-HCl pH 8.0, 100 mM NaCl, 6 mM MgSO₄) to the desired working concentration. The phage input per reaction was 2 × 10¹⁰ PFU for VirScan (VIR3) and 4 × 10¹⁰ PFU for HumanScan (Pep2.2). Chloramphenicol and kanamycin were added to final concentrations sufficient to inhibit bacterial growth. plasma samples were diluted in PBS to 0.2 µg total IgG/µL, and 10 µL of diluted plasma (corresponding to ∼2 µg antibody) was added to each well containing 1 mL of phage library. Plates were sealed and incubated on a rotator at 4°C for ∼20 hours to allow antibody–phage complex formation. Antibody-bound phage particles were captured using Protein A and Protein G Dynabeads (20 µL each per reaction). Immunoprecipitation reactions were incubated on a rotator at 4 °C overnight or for 4–6 hours at room temperature. Beads were subsequently washed three times with TBST using magnetic separation to remove unbound phage. Following washing, beads were resuspended in 40 µL sterile water and transferred to PCR plates. Phage particles were lysed by heating at 95 °C for 10 minutes to release phage DNA.

## Library Preparation and PCR Amplification

Phage DNA encoding peptide inserts was amplified using a two-stage PCR strategy with Q5 DNA polymerase. For PCR1, 20 µL of lysed phage template was combined with Q5 reaction buffer, dNTPs, primers IS7 and IS8, and Q5 polymerase. PCR cycling conditions consisted of an initial denaturation at 98°C for 30 s, followed by 29 cycles of 98°C for 5 s, 66°C for 10 s, and 72°C for 30 s, with a final extension at 72°C for 2 minutes. For PCR2, 1 µL of PCR1 product was amplified using primers IS4 and indexed reverse primers to introduce Illumina adapters and sample-specific barcodes. PCR2 conditions consisted of an initial denaturation at 98°C for 30 s, followed by 7 cycles of 98°C for 5 s, 68°C for 10 s, and 72°C for 30 s, with a final extension at 72°C for 2 minutes. PCR2 products were diluted and quantified by nested probe qPCR using a Luna Universal Probe qPCR kit (New England Biolabs). All primer and probe sequences for PCR1, PCR2, qPCR quantification, and downstream sequencing were sourced from Shrock et al.^25^.

## Library Pooling and Sequencing

Indexed PCR products were pooled in equimolar amounts and resolved on 2% TAE agarose gels. Bands corresponding to the expected amplicon sizes (∼376 bp for VirScan libraries and ∼478 bp for human peptidome libraries) were excised and purified using a QIAquick Gel Extraction Kit (Qiagen). Purified libraries were quantified by Qubit fluorometry and fragment size distribution was confirmed using a TapeStation with the High Sensitivity D1000 kit. Sequencing libraries were pooled to obtain approximately 100 ng total DNA and sequenced on an Illumina NovaSeq platform using single-end 100 bp reads with a 7 bp index read. Custom T7 sequencing primers were used to initiate reads within the phage construct. VirScan libraries were sequenced using the T7 Illumina Read1-A primer, whereas human peptidome libraries were sequenced using a mixture of T7 Illumina Read1-A and Read1-B primers^25^ to ensure efficient read initiation across constructs. Sequencing reads were exported in FASTQ format for downstream alignment and peptide enrichment analysis.

## Data Processing and Analysis

### Read Alignment and Peptide Counting

Raw fastq files were demultiplexed using sample-specific indices. Reads were aligned to the reference peptide library (vir3.fasta^20,25^ and Human Proteome library (Pep2)^22,27^ using Bowtie (v1.2.2) with zero mismatches allowed to ensure high specificity. Read counts were assigned to each peptide based on perfect match to the reference.

## Sequencing depth and quality control

Sequencing depth was assessed prior to normalization. Retained samples had a median sequencing depth of 4.73 × 10⁶ reads (IQR, 3.61 × 10⁶–6.39 × 10⁶), corresponding to approximately 41 reads per peptide. Sequencing depth was comparable across study groups, with median depths of 4.30 × 10⁶ reads for acute IM samples, 4.40 × 10⁶ for one-year samples, 3.92 × 10⁶ for EBV-seropositive individuals without a history of IM, and 3.10 × 10⁶ for EBV-seropositive individuals with a history of IM. Samples with insufficient sequencing depth, substantial imbalance in read counts between technical replicates, or alignment rates below 80% were excluded before downstream analyses

## Technical replicate quality control

Each sample was analyzed in two independent immunoprecipitation (IP) technical replicates. Raw peptide counts were normalized to counts per million (CPM) and transformed as log₁₀(CPM + 1). Replicate reproducibility was assessed by calculating the Pearson correlation coefficient between the two IP replicates across all peptides in the respective library. For both VirScan and HumanScan, reads were summed across sequencing lanes for each replicate, and samples were retained if each replicate met a minimum sequencing depth of 100,000 reads, the replicate Pearson correlation coefficient was ≥0.45, and the ratio of the larger to smaller replicate library size was ≤8 (Figures S1, S2, S8, and S9).

Peptide-specific background enrichment was estimated using 16 no-serum mock immunoprecipitation wells for VirScan and 21 for HuScan. Read counts from individual mock IP wells were normalized to counts per million (CPM) and used to calculate the peptide-specific background mean and standard deviation for Z-score calculation (Figures S1C–D, S8D and S8F).

### Samples included in analysis

Sixty-seven participants contributed paired acute and one-year samples, together with 30 EBV-seropositive individuals without a history of IM, 20 with a prior history of IM, and 10 EBV-seronegative individuals, giving 194 samples in total. Following the quality control described above, 169 VirScan samples passed: 59 of 67 acute, 56 of 67 one-year, 29 of 30 seropositive without IM history, 16 of 20 seropositive with IM history, and 9 of 10 EBV-seronegative, comprising 50 participants with both timepoints retained (Figures S1, S2 and S3). For HumanScan, 188 samples were included in the analysis: 64 acute, 64 one-year, 30 seropositive without IM history, 20 seropositive with IM history, and 10 EBV-seronegative, comprising 61 participants with both acute and one-year samples retained (Figure S3). The sequence homology and co-recognition analyses were restricted to the 164 samples that passed QC in both VirScan and HumanScan, comprising 57 acute IM, 53 one-year, 29 EBV-seropositive without IM history, 16 EBV-seropositive with IM history, and 9 EBV-seronegative samples. Among these, paired acute and one-year samples were available for 46 participants (Figure S3).

## Z-score–based quantification of peptide enrichment

Peptide-level antibody binding was quantified using a Z-score–based approach adapted from previously described VirScan normalization methods^24^. Raw next-generation sequencing read counts for each peptide were aggregated across all plates into a unified peptide-by-sample matrix that preserved individual no-serum control wells. Raw peptide counts were normalized on a per-well basis using CPM after adding a pseudocount of 0.01, and zero background standard deviations were replaced with the smallest nonzero standard deviation across the library. Peptide-specific background binding was estimated from the no-serum (mock immunoprecipitation) control wells by calculating the mean and standard deviation of CPM-normalized counts for each peptide Peptide Z-scores were then calculated independently for each technical replicate as the difference between the CPM-normalized peptide count and the corresponding mock IP mean, divided by the mock IP standard deviation.

## Hit calling and positivity matrix construction

Peptide-level Z-scores were calculated relative to the distribution of normalized read counts observed in mock immunoprecipitation control wells. Following technical replicate quality control, Z-scores were averaged across replicates, and peptides with an enrichment Z-score ≥3.5 were considered reactive. EBV-seronegative controls were included to assess background antibody reactivity at the applied positivity threshold. A binary peptide-by-sample matrix was generated from these calls, with averaged Z-scores retained alongside it for analyses requiring continuous measurements.

For the human peptidome, Z-scores were calculated from CPM-normalized read counts relative to the CPM-normalized mock IP controls. Because no equivalent negative reference exists for human peptides, a fold-enrichment criterion was added. A human peptide was considered reactive when the mean Z-score was ≥3.5 and mean enrichment over the mock IP background was ≥5-fold. For the EBV–human homology screen, the fold-enrichment threshold was relaxed to ≥1 to allow broader identification of candidate peptide pairs for co-recognition analysis. HumanScan peptide coordinates were assigned by mapping T7-Pep2 sequences to RefSeq and UniProt protein references. For oligos containing in-frame stop codons, only the translated amino-acid sequence upstream of the first stop codon was used for coordinate assignment. Protein coordinates were successfully assigned to 258,847 of 259,345 peptides (99.81%); the remaining 498 peptides (0.19%) could not be assigned unambiguous coordinates and were left unresolved.

## EBV strain representation and peptide de-duplication

The VirScan library included 56–amino-acid EBV peptides designed to capture sequence diversity across multiple EBV strains. Peptides were selected based on amino-acid similarity, and redundant peptides were collapsed so that identical sequences shared across strains were represented only once in the final library. In the strain annotation, each retained peptide is labeled by a representative strain (e.g., AG876, B95-8, GD1), reflecting the source sequence record used during library construction rather than implying strain-specificity. When peptides shared the same protein annotation and peptide coordinates but differed in sequence between strains, both versions were retained as separate peptides (Figure S4A). As a result, identical peptide sequences were rare, and each strain contributed largely unique peptide tiles that collectively provided broad coverage of the EBV proteome. We identified only a small number of peptides with different strain annotations that nonetheless encoded identical amino acid sequences. Pairwise Pearson correlations were calculated across the mean replicate Z-scores of all 169 QC-passed VirScan samples for peptides with identical amino acid sequences. Duplicate peptide pairs with Pearson correlation coefficients >0.85 are shown in Figure S4B. For all peptide-level analyses and figures, sequence-distinct peptide variants were evaluated independently and displayed with their representative strain annotation in brackets.

## Luminex characterization of EBNA1 and CRYAB antibody responses

Previously published Luminex measurements of antibody binding and functional activity against EBNA1 (aa393–448) and CRYAB (aa1–90) were available for the same plasma samples analyzed by PhIP-seq in the present study.^19^ These data were used to further characterize antibody responses in samples identified as reactive to CRYAB by HumanScan and either EBNA1 peptide variant (B95-8 or AG876) by VirScan. Assay-specific positivity thresholds from the original study were retained. Competitive blocking positivity was defined as a reduction of at least 50% in CRYAB antibody binding following competition with EBNA1 peptide.

## Statistical Analyses and Visualization

Statistical analyses were conducted using custom Python scripts executed on a high-performance computing (HPC) cluster. Fisher’s exact test was used for independent group comparisons, and McNemar’s exact test was used for paired longitudinal comparisons (Acute vs. 1 Year). The Mann–Whitney U test was used for independent comparisons of continuous variables. P-values were adjusted for multiple comparisons using the Benjamini–Hochberg false discovery rate (FDR) method. Effect sizes were calculated using Cohen’s h for proportion-based comparisons and Cohen’s d for continuous enrichment comparisons, with a threshold of ≥0.7 applied where indicated for figure selection. Python libraries included pandas and NumPy for data handling, SciPy for statistical testing, and Matplotlib and Seaborn for data visualization.

## Results

### EBV-specific antibody recognition evolves following primary infection and differs according to IM history

To characterize the development and persistence of EBV-specific antibody responses following primary infection, we first examined antibody recognition across the EBV proteome using VirScan. Protein-level antibody reactivity was assessed in 50 individuals with paired samples collected during acute IM and one year later, and in EBV-seropositive individuals with (n = 16) and without (n = 29) a history of IM. Antibody recognition was mapped across functional and life-cycle categories of EBV proteins, using the maximum prevalence of the two highest-ranking peptides per protein to summarize antibody recognition within each study group (Figure 1).

**Figure 1.**
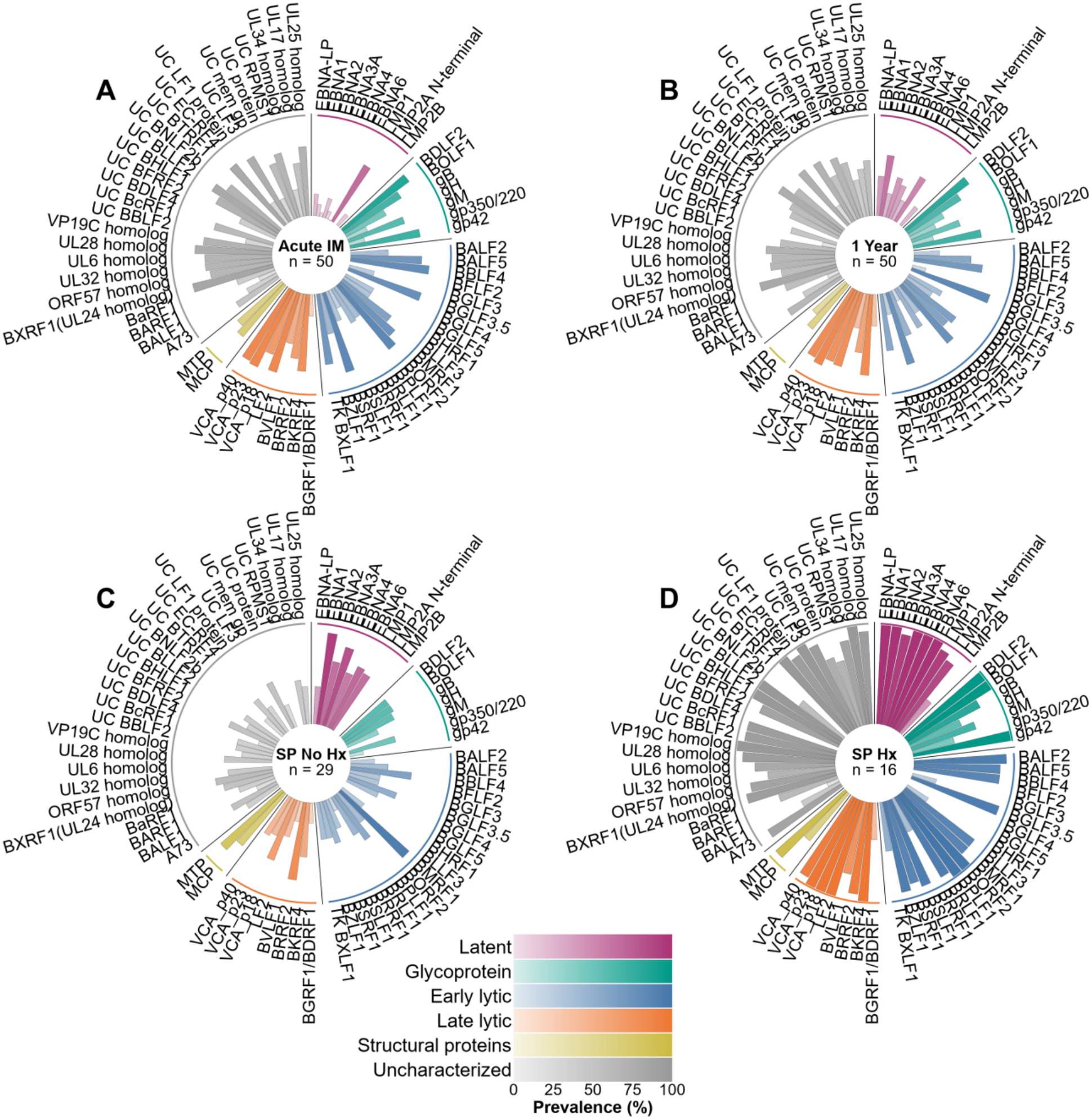
Antibody recognition of EBV proteins. Radial plots show antibody reactivity to EBV proteins during (A) acute IM (n = 50), (B) one year after IM (n = 50), and in EBV-seropositive individuals without (C, n = 29) or with (D, n = 16) a history of IM. Acute and one-year samples were paired. Peptides with identical amino acid sequences within each protein were counted once. Peptides were filtered using a minimum reactivity prevalence of 12%, and proteins with at least two qualifying peptides were retained within each comparison or group. For the longitudinal comparison, peptides were ranked by the absolute difference in prevalence between acute and one-year samples, whereas for the seropositive groups, peptides were ranked by prevalence within each group. Bar height and color intensity represent the maximum prevalence of the two highest-ranking peptides per protein. Proteins are grouped by functional and life-cycle categories, with their positions maintained across all four panels.

During acute IM, antibody responses primarily focused on glycoproteins, early and late lytic proteins, and several uncharacterized proteins, with limited recognition of latent proteins (Figure 1A). At one year, antibody recognition of latent proteins, particularly members of the EBNA family, increased. (Figure 1B).

Compared to EBV-seropositive individuals without a history of IM (Figure 1C), EBV seropositive individuals with a history of IM exhibited broader antibody recognition across the EBV proteome, including latent proteins, glycoproteins, early and late lytic proteins, and uncharacterized proteins (Figure 1D).

While the proteome-wide profiles illustrate the overall prevalence of antibody recognition to EBV proteins, they do not capture how extensively peptides within proteins are targeted. We therefore examined antibody breadth within the protein by calculating the percentage of reactive peptide regions per protein. To account for differences in protein size and peptide representation across EBV strains, antibody breadth was normalized to the expected number of overlapping peptide regions within each protein.

Considerable variation in antibody breadth was observed both between proteins and among individuals within each study group (Figure S5A). With the exception of VCAp18, the percentage of peptides recognized across each protein was lower for lytic and structural proteins than for latent proteins. EBV-seropositive individuals without a history of IM generally exhibited more restricted recognition within individual proteins than EBV-seropositive individuals with a history of IM, particularly for EBNA1, EBNA4, and VCA p18.

The magnitude of antibody reactivity to peptides also differed across proteins (Figure S5B). High levels of antibodies to VCA p18 were detected across all groups; thus, antibody responses to VCA p18 were characterized by broad peptide and high antibody enrichment. In contrast, antibody responses to glycoproteins were generally restricted to a small proportion of the protein and exhibited low Z-scores overall; the exception was that the breadth of antibodies to gH was low while the magnitude of antibody reactivity was high. Antibodies to some latent proteins (e.g., EBNA1) demonstrated broad recognition and high magnitude, while antibodies to other latent proteins (e.g., EBNA3, LMP1) demonstrate greater breadth but limited magnitude. Thus, differences in antibody recognition between study groups were reflected not only in the number of proteins and peptide regions recognized but also in the magnitude of responses to individual regions.

## EBV peptide-specific antibody responses evolve and breadth increases after IM

To distinguish EBV peptide-specific antibody responses from background reactivity, we compared peptide enrichment in acute IM (n = 59) and one-year samples (n = 56) independently against EBV-seronegative controls (n = 9). Numerous peptide-specific responses exhibited both high seroprevalence and significantly greater enrichment than seronegative controls. Again, the prevalence of recognition varied considerably across peptide regions derived from the same protein, indicating that antibody recognition was preferentially directed toward particular regions rather than uniformly distributed across the protein (Figure S6A–B).

Comparison of peptide-specific antibody prevalence within the paired longitudinal cohort (n = 50) revealed that these patterns of recognition were not static. Although several peptide-specific responses remained prevalent throughout the first year following IM, others increased or declined, with different trajectories observed even among peptides derived from the same protein (Figure 2A–E). Among early lytic antigens, antibody recognition of BRLF1 (aa309–364, AG876; 86% to 82%) and BGLF3.5 (aa1–56, AG876; 78% to 84%) remained common one year after IM. In contrast, recognition of two distinct regions of BZLF1 declined over the same period (aa57–112, AG876; 28% to 10%, and aa141–196, AG876; 42% to 22%). Changes among proteins involved in viral DNA replication were not uniform: antibody prevalence decreased for BALF5 (aa29–84, AG876; 72% to 58%) but increased for BSLF1 (aa113–168, B95-8; 32% to 48%) (Figure 2A).

**Figure 2.**
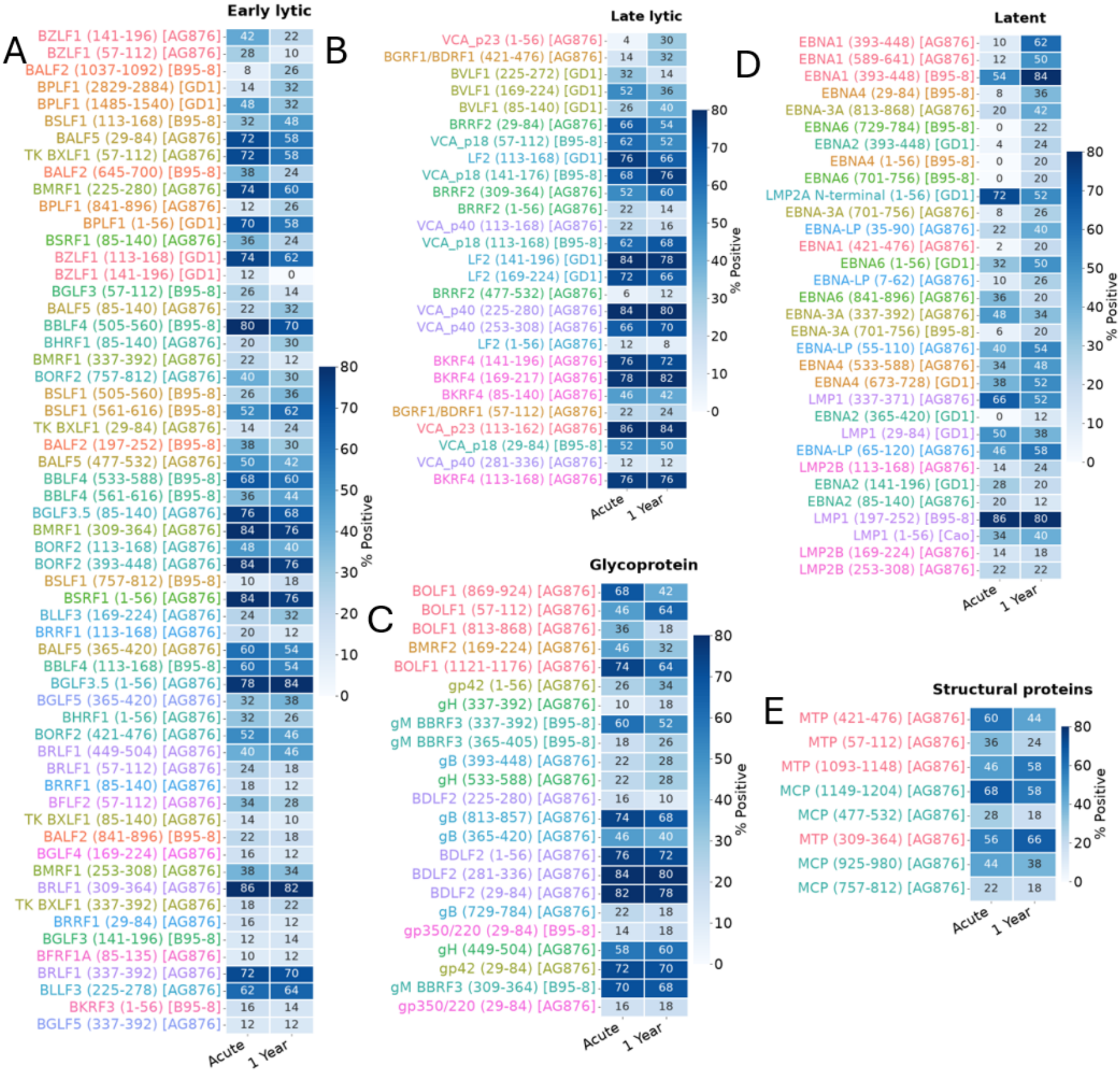
EBV peptide-specific antibody recognition in individuals with IM at acute presentation and one-year post-IM. Each row represents a 56-amino acid EBV peptide (labeled by protein name and amino acid position). Target peptides are grouped into panels by EBV viral lifecycle phase: (A) Early Lytic, (B) Late Lytic, (C) Glycoproteins, (D) Latent, and (E) Structural Proteins. Cell color and annotated values indicate the percentage of individuals with a positive antibody response (% positive) to each peptide at acute IM presentation and one-year follow-up. Samples represent paired longitudinal collections from the same individuals at both timepoints (n = 50 matched pairs). Antibody seroprevalence > 12% in at least two groups are shown, with a maximum of four peptides per protein prioritized by mean prevalence across groups. Peptides annotated as putative, homologs, fragments, or probable were excluded. The color scale represents antibody prevalence from 0 to 80%, with values above 80% displayed at maximum color intensity. Bracketed labels indicate the representative EBV strain annotation for each peptide (AG876, B95-8, GD1, Raji, Cao, or P3HR-1).

Among late lytic antigens, antibody prevalence remained above 75% at both timepoints for VCA p23 (aa113–162, AG876; 86% and 84%), VCA p40 (aa225–280, AG876; 84% and 80%), and BKRF4 (aa169–217, AG876; 78% and 82%). Antibody recognition of VCA p18 also persisted at one year, with no statistically significant changes in prevalence for either the C-terminal (aa141– 176, B95-8; 68% and 76%) or N-terminal region (aa57–112, B95-8; 62% and 52%) (Figure 2B). Antibody recognition of several envelope glycoproteins persisted one year after IM, including specific peptide regions of gB (aa813–857, AG876; 74% to 68%), gp42 (aa29–84, AG876; 72% to 70%), and gM/BBRF3 (aa309–364, B95-8; 70% to 68%, and aa337–392, B95-8; 60% to 52%).

More pronounced changes were observed for two regions of BOLF1, with antibody prevalence increasing from 46% to 64% for aa57–112 (AG876) and declining from 36% to 18% for aa813– 868 (AG876) (Figure 2C). Among structural proteins, recognition of the major tegument protein (aa1093–1148, AG876) increased from 46% to 58%, whereas recognition of the major capsid protein (aa1149–1204, AG876) declined from 68% to 58% (Figure 2E).

The direction of change in antibody prevalence differed between latent nuclear and membrane antigens. Recognition of several regions of latent nuclear antigens increased over the first year following IM, including EBNA-LP (aa35–90, AG876; 22% to 40%, and aa55–110, AG876; 40% to 54%) and EBNA2 (aa393–448, GD1; 4% to 24%). A corresponding increase was not evident among latent membrane proteins. Although recognition of LMP1 (aa197–252, B95-8) remained high (86% to 80%), antibody prevalence declined for another region of LMP1 (aa337–371, AG876; 66% to 52%) and the N-terminal region of LMP2A (aa1–56, GD1; 72% to 52%) (Figure 2D).

Antibody recognition was not restricted to well-characterized EBV antigens. Several peptide regions derived from proteins with undefined functional or life-cycle classifications were recognized by more than 70% of individuals during acute IM and remained frequently recognized at one year, including BLLF2 (aa1–56, AG876; 80% at both timepoints, and aa85–140, AG876; 80% to 76%), EC-RF4 (aa169–224, B95-8; 74% to 80%, and aa225–280, B95-8; 80% to 72%), and LF3 (aa53–108, B95-8; 74% to 70%). Antibody recognition of other peptide regions within this category became more prevalent at one year, including BFRF2 (aa141–196, B95-8; 40% to 54%), A73 (aa85–126, B95-8; 50% to 64%), and BaRF1 (aa85–140, AG876; 40% to 56%) (Figure S7A).

Paired comparisons using McNemar’s test identified the largest increases in antibody prevalence among latent nuclear antigens (Figure 4A). Antibody recognition of the EBNA1 peptide aa393– 448 based on the Type 1 B95-8 strain was common in IM and increased at 1 year (54% to 84%, P = 0.001). Antibodies to EBNA4 (aa29–84, B95-8; 8% to 36%, P = 0.001, and aa1–56; 0% to 20%, P = 0.002), EBNA6 (aa729–784, B95-8; 0% to 22%, P = 0.001, and aa701–756; 0% to 20%, P = 0.002), and EBNA2 (aa393–448, GD1; 4% to 24%, P = 0.006) also increased. Among lytic antigens, changes included increased recognition of VCA p23 (aa1–56, AG876; 4% to 30%, P = 0.0002) and decreased recognition of BOLF1 (aa869–924, AG876; 68% to 42%, P = 0.004). Three peptides, derived from EBNA1, remained significant after proteome-wide FDR correction: aa1– 56 (GD1; 24% to 72%, FDR = 0.003), aa393–448 (AG876; 10% to 62%, FDR = 0.002), and aa589–641 (AG876; 12% to 50%, FDR = 0.050). Thus, antibody responses in the first year following IM were characterized by sustained recognition of multiple peptides from lytic EBV proteins and preferentially increased recognition of latent nuclear antigens, especially EBNA1.

**Figure 3.**
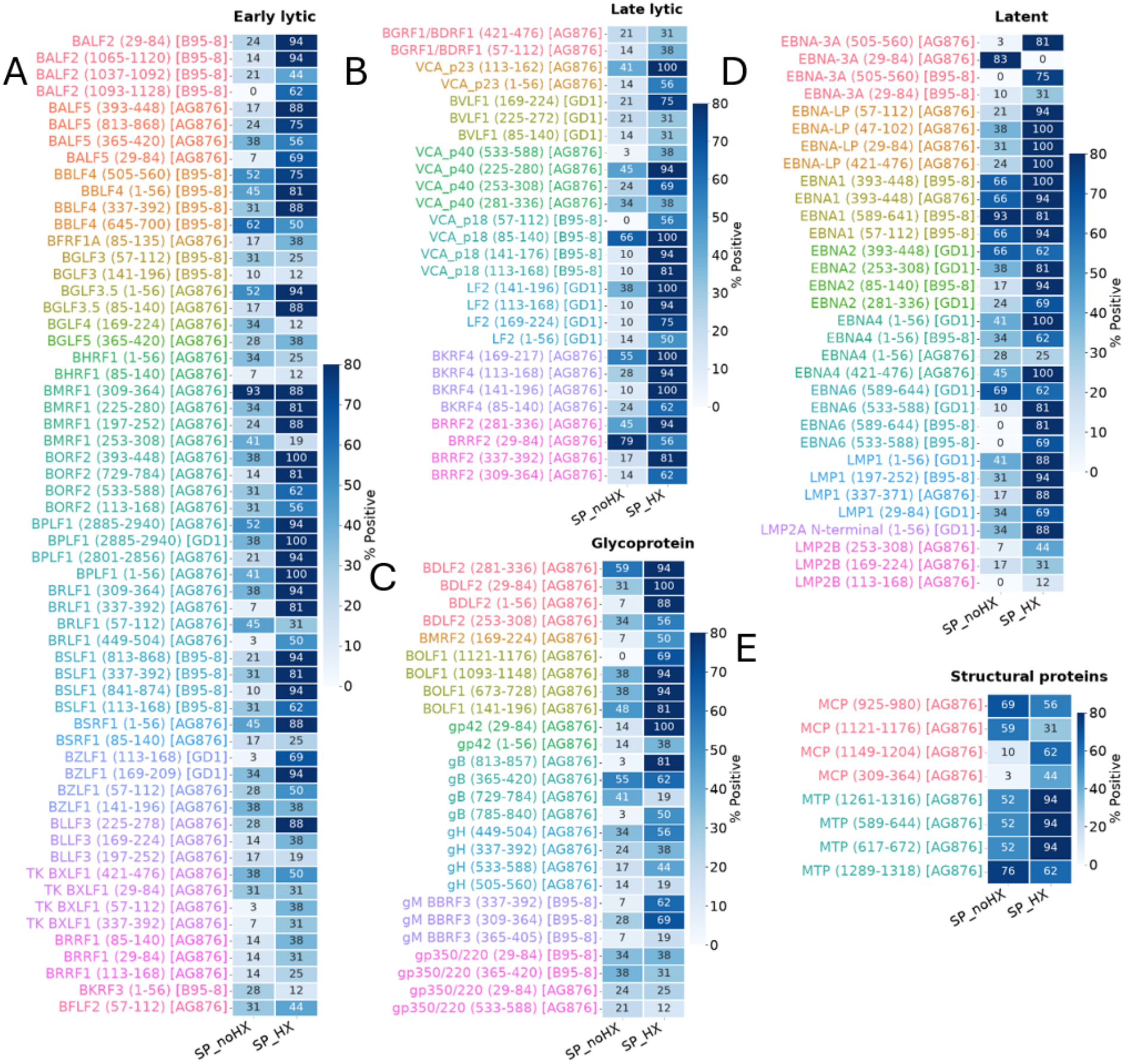
EBV peptide-specific antibody recognition in EBV-seropositive individuals with and without a prior history of infectious mononucleosis. Each row represents a 56-amino acid EBV peptide (labeled by protein name and amino acid position). Peptides are grouped into panels by EBV viral lifecycle phase: (A) Early Lytic, (B) Late Lytic, (C) Glycoproteins, (D) Latent, and (E) Structural Proteins. Cell color and annotated values indicate the percentage of individuals with a positive antibody response (% positive) to each peptide in EBV-seropositive individuals without a prior history of IM (SP no Hx; n = 29) and with a prior history of IM (SP with Hx; n = 16). Only antibodies with a seroprevalence of ≥ 12% in at least two groups are shown, with a maximum of four peptides per protein prioritized by mean prevalence across groups. Peptides annotated as putative, homologs, fragments, or probable were excluded. The color scale represents antibody prevalence from 0 to 80%, with values above 80% displayed at maximum color intensity. Bracketed labels indicate the representative EBV strain annotation for each peptide (AG876, B95-8, GD1, Raji, Cao, or P3HR-1).

**Figure 4.**
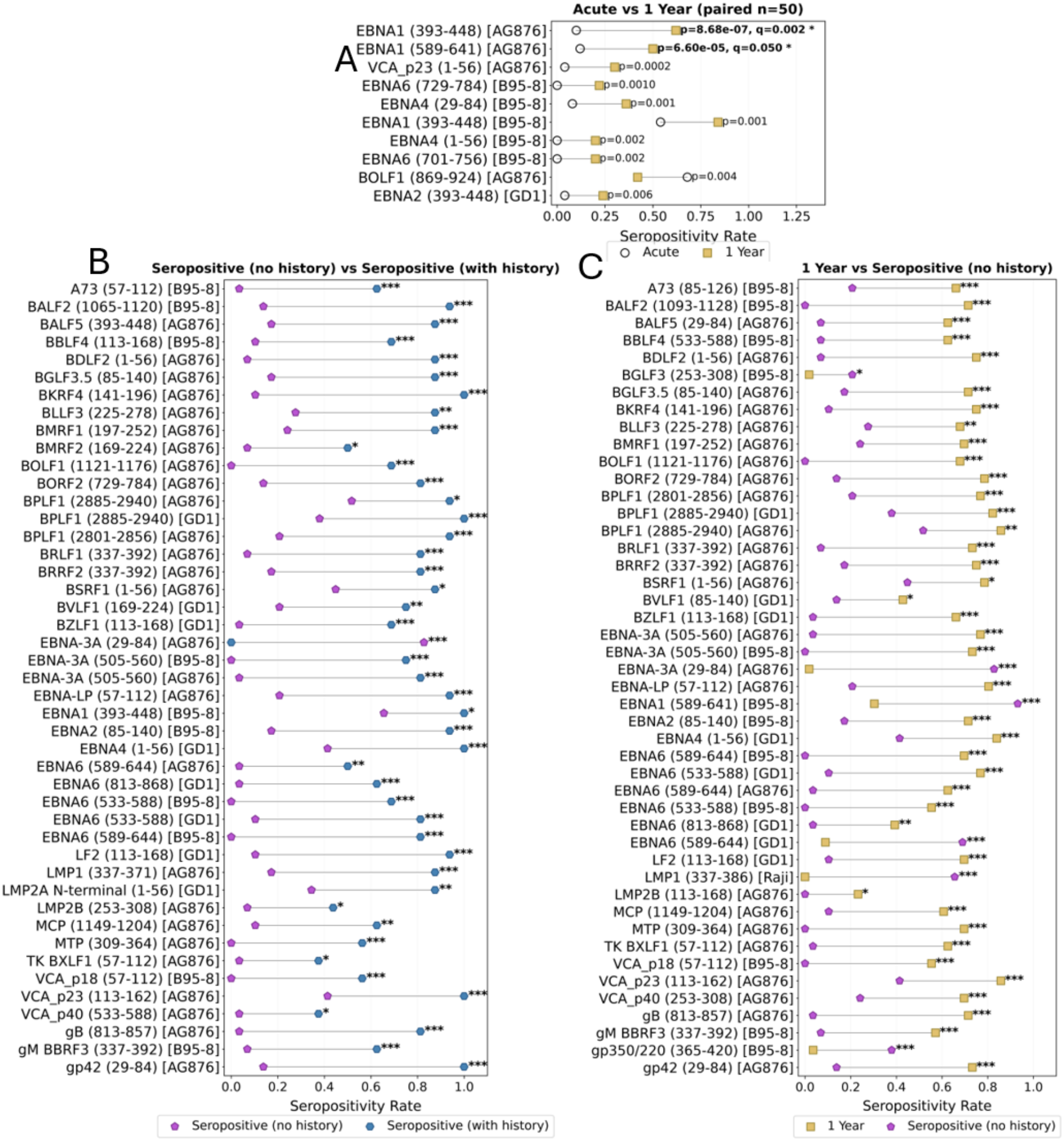
Differential EBV peptide-specific antibody responses across study groups. Each point represents the seropositivity rate (proportion of individuals with a positive antibody response) for an EBV peptide, labelled by protein name, amino acid position and strain, with strains analyzed separately. Connecting lines link the two groups compared for each peptide. Peptides annotated as putative, uncharacterized, homologs, fragments or probable were excluded from display. (A) Acute versus 1 Year post-IM: paired comparison by exact two-sided McNemar test in 50 matched individuals. The 10 peptides with the lowest p values are shown, with exact p values annotated; Benjamini-Hochberg q values are also shown for peptides that remained significant after FDR correction (q < 0.05). (B) EBV-seropositive individuals without versus with a history of IM: independent comparison by two-sided Fisher’s exact test (n = 29 versus n = 16). (C) 1 Year post-IM versus EBV-seropositive individuals without a history of IM: independent comparison by two-sided Fisher’s exact test (n = 56 versus n = 29). For panels B and C, peptides significant after FDR correction are shown, and asterisks indicate the q value (*** q < 0.001; ** q < 0.01; * q < 0.05). P values for each comparison were adjusted by the Benjamini-Hochberg procedure across all strain-specific EBV peptide rows tested in that comparison. Bracketed labels indicate the representative EBV strain annotation for each peptide (AG876, B95-8, GD1, Raji, Cao, or P3HR-1).

## Reduced breadth of the EBV-specific antibody repertoire in seropositive individuals without a history of IM

We next examined whether antibody specificity and breadth differed among EBV-seropositive individuals according to their history of IM. EBV-seropositive individuals with a history of IM (n = 16) recognized a median of 552 peptides (IQR 503.5–564.5), compared with 159 peptides (IQR 91–268) recognized by those without a history of IM (n = 29; Mann–Whitney P = 1.02 × 10⁻⁷). Requiring at least two positive peptides per protein, the corresponding median numbers of recognized proteins were 59 and 32 (P = 9.85 × 10⁻⁸). Greater peptide breadth in individuals with prior IM extended across latent (166 versus 64), early lytic (121 versus 41), late lytic (43 versus 17), structural (16 versus 9), and glycoprotein antigens (38 versus 16), as well as proteins with undefined functional or life-cycle classifications (161 versus 23). All six categories differed significantly after multiple-testing correction (FDR < 0.001).

Direct comparisons using Fisher’s exact test identified 457 peptide responses that differed significantly after FDR correction, of which 453 were more prevalent in individuals with prior IM. Among latent antigens, recognition was substantially higher for EBNA-LP (aa57–112, AG876; 94% versus 21%, FDR = 4.67 × 10⁻⁵), EBNA3A (aa505–560, AG876; 81% versus 3%, FDR = 2.64 × 10⁻⁶), and EBNA1 (aa393–448, B95-8; 100% versus 66%, FDR = 0.040) (Figures 3D and 4B).

Higher antibody prevalence in EBV seropositive individuals with prior IM extended to BPLF1 (aa2801–2856, AG876; 94% versus 21%, FDR = 4.67 × 10⁻⁵), VCA p18 (aa141–176, B95-8; 94% versus 10%, FDR = 1.39 × 10⁻⁶), and the major tegument protein (aa589–644, AG876; 94% versus 52%, FDR = 0.035). Among glycoproteins, pronounced differences were observed for gp42 (aa29– 84, AG876; 100% versus 14%, FDR = 4.69 × 10⁻⁷), gB (aa813–857, AG876; 81% versus 3%, FDR = 2.64 × 10⁻⁶), and gM/BBRF3 (aa337–392, B95-8; 62% versus 7%, FDR = 9.43 × 10⁻⁴).

Recognition of another gM/BBRF3 region (aa309–364, B95-8; 69% versus 28%) did not differ significantly after FDR correction (Figures 3A–C, 3E, and 4B). Differences also extended to proteins with undefined functional classifications, including A73 (aa29–84, B95-8; 88% versus 38%, FDR = 0.010) (Figure S7B).

Despite their narrower antibody repertoire, individuals without a history of IM preferentially recognized four peptides, all derived from latent antigens. These included EBNA3A (aa29–84, AG876; 0% in SP-Hx versus 83% in SP-noHx, FDR = 1.39 × 10⁻⁶, and aa897–925, AG876; 0% in SP-Hx versus 45% in SP-noHx, FDR = 0.0084), LMP1 (aa337–386, Raji; 6% in SP-Hx versus 66% in SP-noHx, FDR = 9.43 × 10⁻⁴), and a latent membrane protein 1 fragment (aa29–61, GD1; 6% in SP-Hx versus 48% in SP-noHx, FDR = 0.035) (Figures S6B, 3D, and 4B). Thus, the narrower repertoire was not simply a subset of that observed in individuals with prior IM but included distinct peptide specificities.

No differences were detected in the breadth of peptide-specific antibody responses after FDR correction between individuals sampled one year after IM (n = 56) and EBV-seropositive individuals with prior IM. In contrast, 517 peptides differed significantly between one-year samples and individuals without prior IM, of which 476 were more frequently recognized at one year. Preferential recognition of EBNA3A (aa29–84, AG876; 2% at one year versus 83% in SP-noHx, FDR = 6.92 × 10⁻¹²) and LMP1 (aa337–386, Raji; 0% at one year versus 66% in SP-noHx, FDR = 3.34 × 10⁻¹⁰) in individuals without prior IM was also evident in this comparison (Figure 4C).

## Antibodies to human peptides are detected in IM

We previously reported that antibodies functionally cross-reactive to EBNA1 and CRYAB were present in individuals post-IM. In the paired HuScan cohort (n = 61), CRYAB (aa1–90), a small heat shock protein expressed in oligodendrocytes and previously implicated as an autoantigen in MS, was recognized by 11 of 61 individuals (18%) at presentation with acute IM and by 27 of 61 individuals (44%) at one year. Of the 11 individuals with detectable CRYAB antibodies during acute IM, seven remained positive at one year, while 20 additional individuals became positive. Among EBV-seropositive individuals, CRYAB reactivity was detected in 6 of 20 (30%) individuals with a history of IM and 17 of 30 (57%) without a history of IM. Thus, CRYAB reactivity was detected across all EBV-exposed groups and was not restricted to individuals with a history of IM. By contrast, CRYAB reactivity was not detected in any of the 10 EBV-seronegative individuals at the applied positivity threshold.

Using human peptidome PhIP-Seq, antibodies to additional human peptides were detected during acute IM (Figure 5A). For example, recognition of FNIP1 (aa406–495), a protein involved in cellular metabolic regulation, increased from 18% during acute IM to 36% at one year post-IM. Other responses were already prevalent during acute IM and changed relatively little by one year, including OTOP1 (aa541–612; 36% at both timepoints) and TRPM1 (aa721–810; 30% at both timepoints). Thus, antibodies to human peptides were detected in some individuals during acute IM.

**Figure 5.**
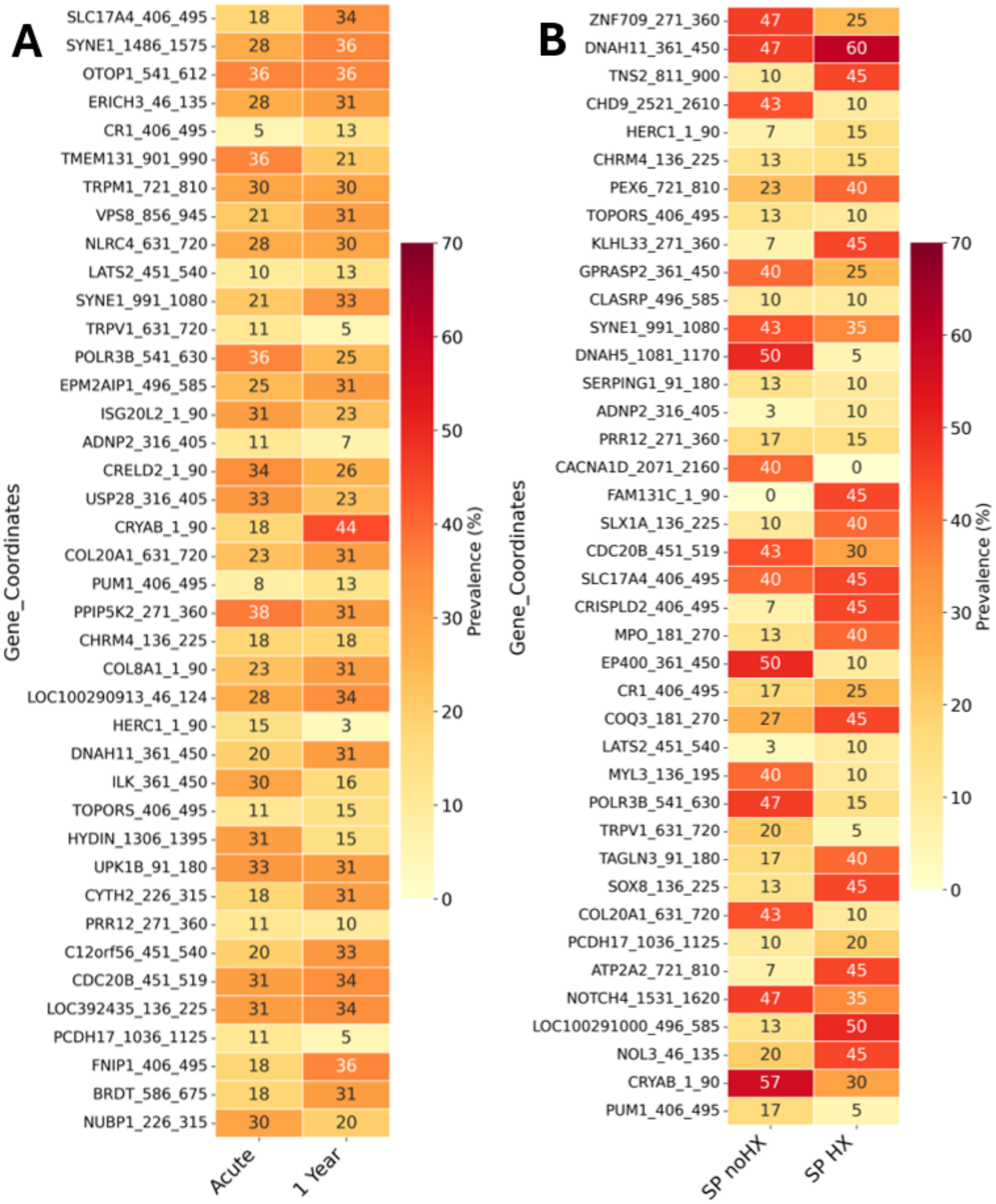
Antibodies to human proteome peptides are detected in individuals following EBV infection. Heatmaps showing antibodies to human proteome peptides enriched in individuals following EBV infection: (A) individuals with IM at acute presentation and one year post-IM (paired samples from the same 61 donors at both timepoints) and (B) EBV-seropositive individuals without (SP noHX; n = 30) and with (SP HX; n = 20) a prior history of IM. Peptides are shown if prevalence was at least 10% in at least one of the two groups in the panel and no reactivity was detected in EBV-seronegative controls (10 donors). Each row represents one peptide, identified by gene name and amino acid coordinates; where allelic variants share the same label, only the strongest-responding variant is shown. Cell color and the annotated values indicate the percentage of samples within the group reactive to the peptide. The color scale represents prevalence from 0 to 70%. Each panel shows up to 40 peptides: the prespecified Table 1 peptides passing the filters, together with the remaining peptides of highest maximum prevalence.

**Table 1.** EBV–human peptide pairs identified by sequence homology and co-recognition (VirScan and HumanScan paired, both-library set)

| **EBV peptide (aa)** | **Strain** | **EBV peptide antibody prevalence (%)** |  |  |  | **P-adj<sup>a</sup>** | **Autoimmune association<sup>b</sup>** | **EBV motif<sup>d</sup>** | **Human peptide homolog (aa)** | **Shared motif<sup>d</sup>** | **Human peptide antibody prevalence (%)** |  |  |  | **Co-recognition, n/N of human-peptide-positive donors (%)<sup>c</sup>** |  |  |  |
|  |  | **Acute** | **1 Year** | **SP-noHx** | **SP-Hx** |  |  |  |  |  | **Acute** | **1 Year** | **SP-noHx** | **SP-Hx** | **Acute** | **1 Year** | **SP-noHx** | **SP-Hx** |
|---|---|---|---|---|---|---|---|---|---|---|---|---|---|---|---|---|---|---|
| EBNA1 (393-448)<sup>e</sup> | AG876 | 9% | 61% | 66% | 94% | 0.007* | MS<sup>5,12-14,49</sup>; PSC<sup>9</sup> | **RRPFF** | CRYAB (1-90) | **RRPFF** | 22% | 50% | 55% | 38% | 0/10 (0%) | 16/23 (70%) | 10/16 (62%) | 5/6 (83%) |
| VCA p18 (141-176) | B95-8 | 67% | 76% | 10% | 94% | <0.001 | MS<sup>50</sup>,SLE<sup>6</sup>,PSC<sup>9</sup> | **PRGA**R**KK** | TMIGD2 (139-228) | **PRGA**P**KK** | 20% | 20% | 7% | 12% | 8/9 (89%) | 9/9 (100%) | 1/2 (50%) | 2/2 (100%) |
| EBNA1 (57-112) | AG876 | 63% | 70% | 48% | 94% | 0.016 | MS<sup>5,23,49,50</sup> | **G**A**GAGGA** | PLCH2 (1036-1125) | **G**E**GAGGA** | 20% | 11% | 21% | 25% | 7/9 (78%) | 5/5 (100%) | 4/6 (67%) | 4/4 (100%) |
| BRRF2 (337-392) | AG876 | 78% | 72% | 17% | 81% | <0.001 | MS<sup>49,51,52</sup> | **PGGTSPA** | PLEKHH1 (1081-1170) | **PGGTSPA** | 28% | 24% | 28% | 31% | 8/13 (62%) | 4/11 (36%) | 1/8 (12%) | 4/5 (80%) |
| EBNA4 (197-252) | B95-8 | 78% | 72% | 28% | 75% | 0.023 | MS<sup>50</sup>,ME/CFS<sup>53,54</sup> | A**RSLSAE** | FCRL2 (181-270) | Q**RSLSAE** | 11% | 4% | 52% | 19% | 5/5 (100%) | 2/2 (100%) | 4/15 (27%) | 2/3 (67%) |
|  | GD1 | 63% | 61% | 10% | 69% | <0.001 | MS<sup>50</sup>,ME/CFS<sup>53,54</sup> | **GTRHA**T**T** | FLG (1576-1665) | **GTRHA**E**T** | 17% | 13% | 3% | 12% | 3/8 (38%) | 3/6 (50%) | 0/1 (0%) | 2/2 (100%) |
| EBNA-3A (505-560) | AG876 | 78% | 76% | 3% | 81% | <0.001 | MS<sup>23,50</sup> | **PGRA**F**AP** | FOXD2 (271-360) | **PGRA**A**AP** | 11% | 9% | 10% | 38% | 4/5 (80%) | 3/4 (75%) | 0/3 (0%) | 5/6 (83%) |
|  | B95-8 | 76% | 72% | 0% | 75% | <0.001 | MS<sup>23,50</sup> | **PTVA**L**ER** | COL15A1 (496-585) | **PTVA**P**ER** | 15% | 13% | 3% | 12% | 5/7 (71%) | 5/6 (83%) | 0/1 (0%) | 2/2 (100%) |
| EBNA6 (197-252) | AG876 | 70% | 70% | 31% | 81% | 0.010 | MS<sup>23,50;</sup> ME/CFS<sup>53,54</sup> | **PPAGP**R**E** | GOLGA2 (451-540) | **PPAGP**S**E** | 4% | 20% | 10% | 12% | 1/2 (50%) | 8/9 (89%) | 1/3 (33%) | 2/2 (100%) |
|  | B95-8 | 67% | 65% | 10% | 62% | 0.003 | MS<sup>23,50;</sup> ME/CFS<sup>53,54</sup> | **A**E**VRFLR** | OBSCN (3916-4005) | **A**P**VRFLR** | 13% | 13% | 10% | 12% | 5/6 (83%) | 4/6 (67%) | 1/3 (33%) | 1/2 (50%) |
| gM BBRF3 (337-392) | B95-8 | 61% | 52% | 7% | 62% | <0.001 | MS<sup>17,49</sup> | **NRR**R**SST** | TONSL (811-900) | **NRR**P**SST** | 13% | 13% | 17% | 19% | 4/6 (67%) | 6/6 (100%) | 0/5 (0%) | 1/3 (33%) |
|  |  |  |  |  |  |  |  | **VELE**L**ES** | RIMS1 (496-585) | **VELE**S**ES** | 13% | 4% | 0% | 6% | 3/6 (50%) | 2/2 (100%) | - | 1/1 (100%) |
|  |  |  |  |  |  |  |  | **PSRT**P**SP** | EDC4 (721-810) | **PSRT**R**SP** | 9% | 4% | 3% | 6% | 4/4 (100%) | 0/2 (0%) | 0/1 (0%) | 1/1 (100%) |
| gp42 (29-84) | AG876 | 74% | 72% | 14% | 100% | <0.001 | SLE<sup>55</sup> | **GRVS**A**AA** | KMT2D (4276-4365) | **GRVS**P**AA** | 13% | 13% | 14% | 12% | 4/6 (67%) | 5/6 (83%) | 1/4 (25%) | 2/2 (100%) |
| EBNA2 (85-140) | B95-8 | 72% | 70% | 17% | 94% | <0.001 | MS<sup>47,56</sup> | **GHGPL**A**S** | GLTSCR1 (1216-1305) | **GHGPL**S**S** | 11% | 17% | 10% | 6% | 2/5 (40%) | 7/8 (88%) | 1/3 (33%) | 1/1 (100%) |

Abbreviations: aa, amino acid; EBV, Epstein-Barr virus; IM, infectious mononucleosis; ME/CFS, myalgic encephalomyelitis/chronic fatigue syndrome; MS, multiple sclerosis; PSC, primary sclerosing cholangitis; SLE, systemic lupus erythematosus; SP-Hx, seropositive with IM history; SP-noHx, seropositive without IM history; n/N, dual-positive/human peptide antibody-positive donors. Acute and 1 Year (46 paired donors), SP-noHx (n = 29), and SP-Hx (n = 16) passed QC in both libraries.
<sup>a</sup> Benjamini-Hochberg adjusted P for EBV peptide-specific antibody responses (SP-Hx vs. SP-noHx, two-sided Fisher's exact test; 2,263 peptide rows).
<sup>b</sup> Reported disease-associated antibody responses at the protein level unless peptide-specific reactivity was reported. Sequence homology and co-recognition do not establish cross-reactivity.
<sup>c</sup> Dash indicates no human peptide antibody-positive donors, <sup>d</sup> identical amino acids are bolded, <sup>e</sup> prespecified 5-aa exception (RRPFF).
\\* Benjamini-Hochberg adjusted P for Acute vs. 1 Year (exact McNemar test; 2,263 peptide rows; 4/46 to 28/46, 28 discordant pairs). SP-Hx vs. SP-noHx was not significant (P-adj = 0.272).

A distinct pattern of human peptide recognition was also observed between EBV-seropositive individuals with and without a history of IM (Figure 5B). Several human peptides were recognized more frequently in individuals with a history of IM; DNAH11 (aa361–450), a dynein heavy chain motor protein of cilia, was recognized by 60% of EBV-seropositive individuals with a history of IM compared with 47% of EBV-seropositive individuals without a history of IM. ATP2A2 (aa721– 810), a calcium ATPase that pumps calcium into the sarcoplasmic and endoplasmic reticulum, was recognized by 45% of individuals with a history of IM compared with 7% of those without a history of IM. SOX8 (aa136–225), a transcription factor, was recognized by 45% of individuals with a history of IM compared with 13% of those without a history of IM. CRISPLD2 (aa406– 495), a secreted protein that binds bacterial lipopolysaccharide, was recognized by 45% of individuals with a history of IM compared with 7% of those without a history of IM.

CACNA1D (aa2071–2160), the pore-forming subunit of an L-type voltage-gated calcium channel, was recognized by 40% of EBV-seropositive individuals without a history of IM compared with none of the EBV-seropositive individuals with a history of IM. DNAH5 (aa1081–1170), a dynein heavy chain motor protein of cilia, was recognized by 50% of EBV-seropositive individuals without a history of IM compared with 5% of EBV-seropositive individuals with a history of IM. A history of clinical IM was therefore associated with a distinct pattern of human peptide recognition rather than a uniform increase in reactivity across the human peptidome.

## Co-recognized EBV–human peptide pairs share sequence motifs

Because several antibody responses to human peptides emerged or changed following IM, we next asked whether reactive human peptides shared sequence motifs with EBV peptides. We systematically searched for shared 7-amino acid (7-mer) linear sequence motifs between EBV and human peptides, allowing up to one amino acid mismatch, using the approach described by Maguire et al^28^. The previously characterized RRPFF motif shared by CRYAB and EBNA1 was retained as a prespecified 5-amino acid exception. Motif-matched pairs and their prevalence across study groups are shown in Figure S10. The 19 motif-matched pairs that showed co-recognition, and their prevalence across study groups, are shown in Figure 6 and Table 1.

**Figure 6.**
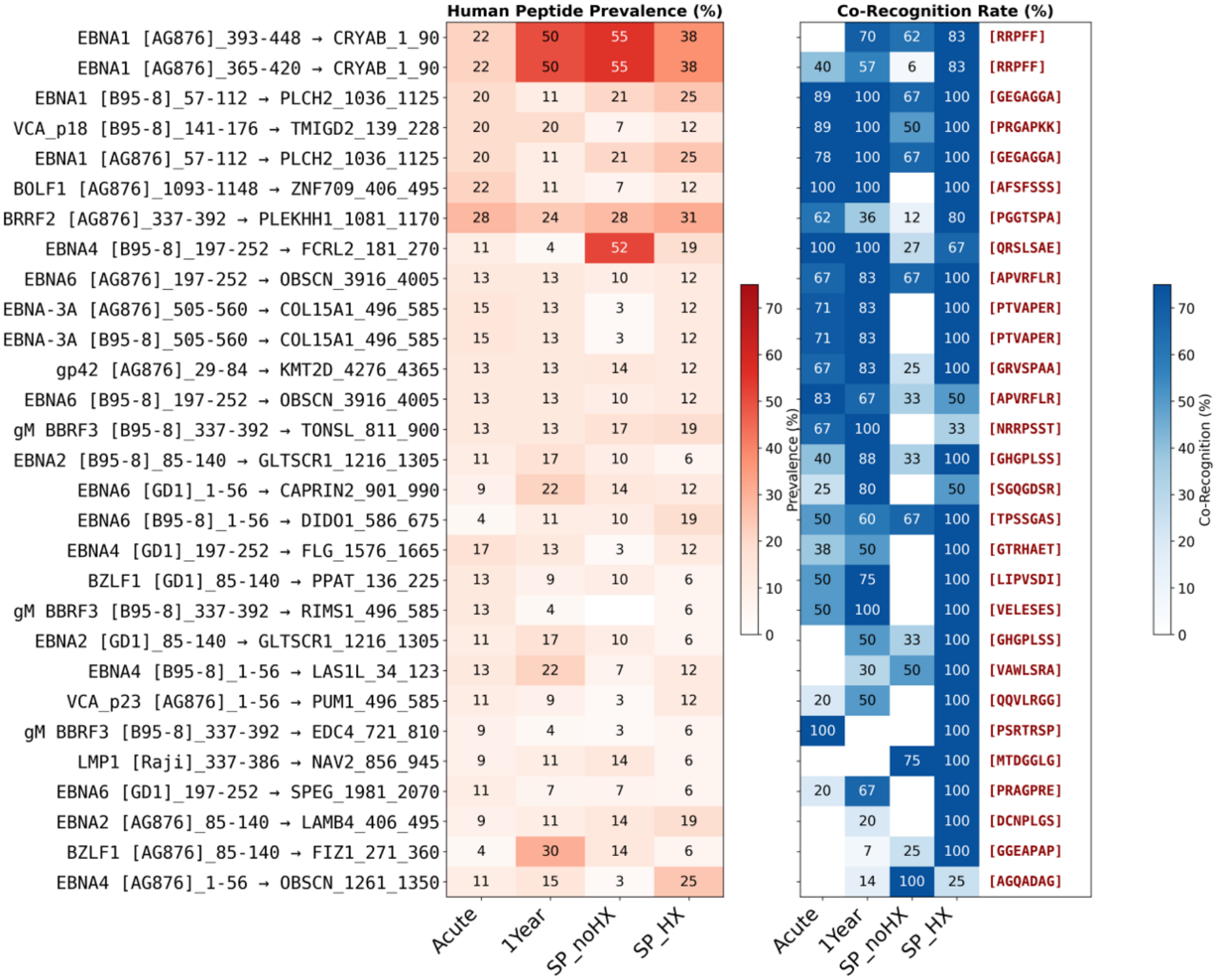
EBV–human peptide sequence homology and co-recognition across study groups. EBV–human peptide pairs sharing a common 7-mer amino acid motif were identified through a systematic molecular mimicry discovery pipeline. For each pair, the EBV and human peptides contain an identical or near-identical (≤1 amino acid mismatch) 7-mer subsequence. Pairs are displayed as EBV peptide (protein_coordinates) → human peptide (protein_coordinates), with the shared 7-mer motif shown in dark red brackets. The top 20 pairs ranked by maximum co-recognition rate in the respective groups are shown. Peptides annotated as putative, uncharacterized, or fragment were excluded. (Left) Human peptide prevalence, the percentage of samples within each group with antibody reactivity to the human peptide. (Right) Co-recognition rate, the percentage of individuals reactive to the human peptide who were also reactive to the corresponding EBV peptide. Because co-recognition requires a VirScan and a HumanScan measurement in the same individual, the IM groups are restricted to the 46 of the 67 paired donors whose samples passed quality control in both libraries at both timepoints (Acute and 1 Year). The seropositive groups are likewise restricted to individuals passing quality control in both libraries (SP noHX; n = 29, and SP HX; n = 16). Numbers within cells indicate the value where above 0%. Color scales represent 0% (white) to 70% (dark red, left panel; dark blue, right panel). Peptides annotated as putative, uncharacterized or fragments were excluded. Bracketed labels indicate the representative EBV strain annotation for each peptide (AG876, B95-8, GD1, Raji, Cao, or P3HR-1).

To determine whether antibody responses to motif-matched EBV and human peptides occurred within the same individuals, we performed a co-recognition analysis. Co-recognition was defined as the proportion of individuals reactive to a given human peptide who were also reactive to EBV peptides that shared sequence homology. Figure 6 shows selected co-recognized EBV–human peptide pairs across the IM and EBV-seropositive groups. The left panel shows the prevalence of antibody reactivity to each human peptide, while the right panel shows the percentage of individuals with antibodies to both the human and EBV peptides that share sequence homology. When a human peptide was motif-matched to more than one sequence-distinct EBV peptide variant, each EBV–human peptide combination was evaluated separately.

Among IM individuals whose samples passed QC in both VirScan and HumanScan, recognition of CRYAB (aa1–90) increased from 10 of 46 (22%) during acute IM to 23 of 46 (50%) at one year. Of the 10 individuals with detectable antibodies to CRYAB during acute IM, seven (70%) recognized EBNA1 (aa393–448, B95-8) whereas none recognized the AG876 variant. At one year, 19 of 23 (83%) recognized the B95-8 variant. Co-recognition of CRYAB and the B95-8 variant was also detected in 11 of 16 (69%) CRYAB-reactive individuals without a history of IM and 6 of 6 (100%) with a history of IM (Figure 6 and Table 1).

Comparison with previously published Luminex measurements^19^ confirmed antibody reactivity to both CRYAB and EBNA1 in 36 (80%) of the total 45 samples identified as dual-positive by VirScan and HuScan. Concordance was highest at one year post-IM, when 18 of 19 (95%) samples were positive for antibodies to both peptides by Luminex. All 19 samples obtained 1 year post-IM exhibited urea-resistant CRYAB binding, indicating affinity maturation. Competitive blocking data were available for 22 samples, including 13 collected at one year post-IM, eight from EBV seropositive individuals without a history of IM, and one from an EBV seropositive individual with a history of IM. Preincubation with EBNA1 competitor peptide reduced CRYAB antibody binding by at least 50% in all 22 samples tested, indicating EBNA1–CRYAB antibody cross-reactivity.

Several co-recognized pairs involved human proteins with neuronal functions. LMP1 (aa337-386 [Raji]) and NAV2 (aa856-945), a protein involved in neurite outgrowth, shared a 7-mer with one mismatch (MTDGG**<u>G</u>**G/MTDGG**<u>L</u>**G) and were co-recognized in 4 (29%) of 14 individuals reactive to NAV2. gM BBRF3 (aa337-392 [B95-8]) and RIMS1 (aa496-585), a protein involved in synaptic vesicle release, shared a 7-mer with one mismatch (VELE<u>L</u>ES/VELE**<u>S</u>**ES) and were co-recognized in 6 (67%) of 9 individuals reactive to RIMS1. EBNA1 (aa57-112 [AG876]) and PLCH2 (aa1036-1125), a phospholipase expressed in the brain and involved in neuronal signaling, shared a 7-mer with one mismatch (G**<u>A</u>**GAGGA/G**<u>E</u>**GAGGA) and were co-recognized in 20 (83%) of 24 individuals reactive to PLCH2. Two additional co-recognized pairs involved human proteins with immune functions. EBNA4 (aa197-252 [B95-8]) and FCRL2 (aa181-270), an Fc receptor-like protein expressed on B cells, shared a 7-mer with one mismatch (**<u>A</u>**RSLSAE/**<u>Q</u>**RSLSAE) and were co-recognized in 13 (52%) of 25 individuals reactive to FCRL2. VCA p18 (aa141-176 [B95-8]) and TMIGD2 (aa139-228), an immunoglobulin superfamily protein involved in T cell costimulation, shared a 7-mer with one mismatch (PRGA**<u>R</u>**KK/PRGA**<u>P</u>**KK) and were co-recognized in 20 (91%) of 22 individuals reactive to TMIGD2.

Several human peptides sharing a 7-mer with a single mismatch to gM/BBRF3 (aa337-392 [B95-8]) were also co-recognized with the EBV peptide. Among individuals reactive to the respective human peptides, co-recognition was observed for TONSL (aa811-900) in 11 of 20 (55%), RIMS1 (aa496-585) in 6 of 9 (67%), and EDC4 (aa721-810) in 5 of 8 (62%). Several of these gM/BBRF3 pairs involved arginine/serine-rich shared motifs, whereas the RIMS1 pair involved a distinct motif.

Of note, antibodies to several EBV peptides represented among the retained EBV-human pairs have been detected in individuals with autoimmune or immune-mediated diseases, including BRRF2, EBNA1, EBNA-3A, EBNA2, and gM/BBRF3 in MS; EBNA1 and gp42 in SLE; EBNA4 in ME/CFS; and EBNA1 in PSC (Table 1).

## Discussion

A history of EBV infection, and specifically IM, are known to increase the risk of subsequent development of autoimmune conditions^2,13,17,29,30^. Cross-reactive antibodies targeting EBNA1 and human peptides with sequence homology have been implicated in autoimmune disease pathogenesis^12–14,31,32^.

Prior studies examining how IM shapes the long-term EBV-specific and cross-reactive antibody repertoires at the epitope level have primarily used a limited group of EBV antigens^33^ and have been conducted in smaller cohorts. Using peptide-resolved PhIP-seq to characterize EBV-specific antibody responses, we found that EBV peptide-specific antibody responses evolved over time following IM; using Phip-seq, broadening of a limited set of EBV-specific antibody responses was also reported in a smaller cohort (N = 18) of individuals with IM^33^.The breadth and intensity of antibody responses in individuals one year following IM were indistinguishable from EBV-seropositive individuals with a history of IM (Figure 1), indicating that the antibody repertoire established in the year following IM is largely stable thereafter.

Despite the breadth of the acute response to lytic and structural antigens, the strongest longitudinal increases were concentrated among latency-associated peptides, including EBNA1 aa393-448 and aa589-641, EBNA2 aa393-448, EBNA4 aa1-56 and aa29-84, and EBNA6 aa701-756 and aa729-784. This is consistent with the transition of CD8 T cell specificities from lytic to latent antigen dominance during convalescence^34–36^. Of interest, peptide-level resolution showed that changes within a viral protein were region specific and, after proteome-wide correction for multiple testing, changes in the levels of only three peptides remained statistically significant, all derived from EBNA1: EBNA1 aa 1-56, aa393-448, EBNA1 aa589-641. Antibody recognition of EBNA1 aa393–448 increased markedly over the first year, whereas neighboring EBNA1 peptide regions showed smaller or no changes. An independent VirScan study recently identified the overlapping EBNA1 393–420 region as the most consistently recognized region of EBNA1, further supporting the immunodominance of this peptide region^37^.

Of interest, a broader range of antibodies to latent and lytic peptides were detected in EBV seropositive individuals with a history of IM than in EBV seropositive individuals without a history of IM. In contrast, antibodies to a small number of peptides, notably EBNA3A aa29-84, EBNA3A aa897-925, latent membrane protein 1 (LMP1) aa337-386), and LMP1 aa29-61, were more commonly detected in EBV-seropositive individuals without a history of IM. That some epitopes are preferentially recognized in the absence of symptomatic infection argues against a simple model in which IM uniformly amplifies an otherwise similar repertoire; the two groups appear to target partly distinct epitope sets.

The biological basis of these differences warrants additional examination. IM in adolescence or adulthood may involve higher levels of viral replication^38^, resulting in more prolonged and greater breadth of antigen exposure than clinically silent infection^39,40^, allowing the immune system to generate responses against a wider range of epitopes. Age at infection may also be relevant; EBV acquired during adolescence occurs in a more antigen-experienced host than infection in early childhood^1^. Differences in EBV sequences, germinal center responses, T cell help^41–43^, or HLA-restricted antigen presentation are additional factors that shape antibody breadth and specificity^43^. HLA-DRB1*15:01, previously shown to be associated with stronger EBNA1-specific responses^19,44^, may specifically contribute to differential antigen processing and epitope targeting; however, the representation of HLA alleles (including HLA DRB1*1501) did not differ significantly across the groups in our current study.

Conventional clinical serology^34,45^ classifies individuals as seropositive or seronegative on the basis of reactivity to whole proteins such as EBNA1 or VCA, and would classify both seropositive groups in our cohort as EBV-positive. The peptide-level data show that this classification conceals substantial heterogeneity: individuals with and without a history of IM recognize markedly different regions within the same proteins. Studies relating EBV serology to disease risk that rely on whole-protein antigens may therefore be averaging over biologically distinct response patterns^46^.

Prior studies^47^ have found that antibody responses to latent EBV antigens, including EBNA2 and members of the EBNA3 family, were detected more frequently in individuals with MS compared with healthy controls. These differences occurred despite similar EBV viral loads between groups, suggesting that the altered serologic profile was not driven by a higher burden of infected cells. However, those analyses were performed at the level of whole viral proteins and did not resolve antibody specificity to individual peptide regions.

We observed broader peptide-level recognition across these same antigen classes in individuals with an IM history compared with seropositive individuals without IM history, including VCA p18 (aa141-176), multiple EBNA2 and EBNA3 peptide regions, and EBNA-LP (aa57-112). Several specific peptide regions that were more broadly recognized in individuals with a history of IM (Figures 3 and 4B), including EBNA1 (aa365-420), EBNA3A (aa505-560), and gM BBRF3 (aa337-392), have been identified in studies of pre-onset MS sera^5,17,23^. The detection of antibodies to these peptides has been associated with increase risk of developing autoimmune diseases. Since we only followed our cohort for one year following IM, we do not have information on whether or not they subsequenctly developed MS or another autoimmune disorder.

The RRPFF motif shared between EBNA1 (aa393–448) and CRYAB is a well-characterized example of EBV-associated molecular mimicry at the antibody level.⁶ Antibodies to CRYAB alone have been associated with increased MS risk (OR = 2.0), whereas the presence of antibodies to both CRYAB and EBNA1 is associated with a substantially greater risk (OR = 9.0).⁶ The motif occurs in multiple human proteins, but the flanking sequence differs between them, with CRYAB sharing the closest sequence context with EBNA1, which may contribute to the selectivity of cross-reactive recognition.⁶ In our cohort, CRYAB antibodies were detected in 22% of individuals at acute IM, implying that they preceded EBV infection. CRYAB–EBNA1 co-recognition was uncommon during acute IM but became substantially more frequent by one year, suggesting that this paired response develops following primary EBV infection. Both CRYAB reactivity and EBNA1–CRYAB co-recognition were also detected in EBV-seropositive individuals without a history of IM, indicating that these responses are not restricted to individuals with a history of IM. Our prior luminex measurements^19^ demonstrated urea-resistant CRYAB binding and complement-depositing activity among individuals with dual reactivity. Competitive blocking supported EBNA1–CRYAB antibody cross-reactivity in all 22 samples tested, including eight samples from individuals without a history of IM. CRYAB antibodies were not detected in EBV-seronegative controls by either HumanScan or Luminex at the applied assay thresholds. Notably, ANO2 and GlialCAM, two other human targets previously linked to EBNA1-associated molecular mimicry, were not detected by either HumanScan or Luminex.

A recent study of individuals with pediatric-onset MS demonstrated that CNS-directed autoreactivity can occur in the absence of detectable EBNA1-specific immunity,^32^ implying that CNS-reactive antibody responses may arise independently of EBNA1-specific immunity. Beyond CRYAB, co-recognition of motif-matched EBV and human peptides extended to proteins with diverse neuronal and immune functions (Figure 6 and Table 1). These included the neuronal proteins NAV2, PLCH2, PUM1, and RIMS1, as well as immune-related proteins such as FCRL2 and TMIGD2. The gM/BBRF3 (337–392) region was particularly notable because it was co-recognized with several human peptides, including TONSL, RIMS1^48^, and EDC4. This same gM region contains the sequence PSPGRNR, which resembles the P-(S/A)-x-(S/G/A)-R-(S/N)-(L/R/K/H) motif recently reported as an MS-associated autoantibody signature^17^. The occurrence of responses to motif-matched EBV and human peptides within the same individuals raises the possibility that sequence similarity may contribute to cross-reactive antibodies following EBV infection. Co-recognition, as defined here, indicates that antibodies to both members of a peptide pair were detected in the same individual; it does not establish that the same antibody recognizes both peptides. Beyond the EBNA1–CRYAB pair, direct binding and competition studies such as competitive blocking would be required to demonstrate antibody cross-reactivity.

Altogether, these findings demonstrate that IM is associated with the establishment of a broad EBV peptide-specific antibody repertoire and co-recognition of human peptides that persists after acute infection and is retained in individuals with a history of IM. Several of the EBV peptides we identified as co-recognized have previously been reported as antibody targets in individuals with autoimmune diseases (Table 1^5,12–14,17,49^), implying that the antibody repertoires associated with autoimmune diseases are shaped during primary EBV infection. The overlap between IM-associated epitope targets identified here and those previously implicated in autoimmune disease studies is notable and warrants further investigation in longitudinal cohorts with known disease outcomes.

## Limitations

A few limitations of our study warrant consideration. First, both the VirScan and human peptidome PhIP-seq assays rely on overlapping linear peptides displayed on bacteriophage. Although this design provides uniform representation of the viral and human proteomes at the peptide level, antibodies recognizing conformational or discontinuous epitopes present in native proteins are likely not detected. Because peptides are expressed in a bacteriophage display system, antibodies recognizing modified post-translationally modified epitopes may be missed or under-represented. In addition, PhIP-seq presents peptides at limited copy number in a competitive library format and systematically yields lower seroprevalence estimates than bead-based immunoassays using the same peptide sequences; prevalence values reported here should therefore be regarded as conservative.

Since clinical follow-up extended only to one year following IM, there is no information on whether any individuals in this cohort have subsequently developed MS or other autoimmune conditions. We therefore cannot determine whether the antibody specificities identified here persist over the longer intervals relevant to autoimmune disease onset, nor whether they bear any relationship to subsequent disease risk. The overlap between epitopes identified in this cohort and those previously reported in studies of MS and other autoimmune conditions is notable; however, establishing whether there is pathogenic significance will require replication of these studies in longitudinal cohorts with documented disease outcomes.

Additionally, the comparison between EBV-seropositive individuals with and without a history of IM was cross-sectional. Age at primary infection, time since infection, and the clinical course of primary infection were not known for EBV seropositive individuals. A history of IM in the seropositive groups was based on self-report and was not independently confirmed by review of clinical records.

Finally, although the co-recognition analysis identifies structured overlap in antibody recognition patterns, co-recognition frequencies were estimated from small numbers of dually reactive individuals and the resulting proportions are imprecise. Co-recognition establishes only that an individual mounted responses to both peptides; it does not demonstrate that a single antibody species binds both viral and host sequences, direct binding and competition studies would be required to establish functional cross-reactivity.

## RESOURCE AVAILABILITY

### Lead contact

(Katherine Luzuriaga)

## Material availability

This study did not generate new unique reagents.

## Data and code availability

Raw PhIP-Seq sequencing data (VirScan and HumanScan human peptidome libraries) and processed peptide read-count and enrichment (z-score) matrices generated in this study have been deposited at the NCBI Gene Expression Omnibus (GEO) under accession number GSE357762.

Any additional information required to reanalyze the data reported in this paper is available from the lead contact upon request.

## ACKNOWLEDGEMENTS

We thank all individuals who participated in these studies. We are grateful to Dr. Stephen Elledge for providing the VirScan and human peptidome PhIP-Seq libraries and their corresponding reference sequences.

Funding for this project was provided by Moderna Therapeutics to RPM and KL. Clinical research resources were provided by the UMass Center for Clinical and Translational Science (NIH UM1 TR005454). The content of this publication does not necessarily reflect the views or policies of the Department of Health and Human Services, nor does mention of trade names, commercial products, or organizations imply endorsement by the U.S. Government.

## Author contributions

**Conceptualization**: KL, RPM, RP, SC; **Methodology:** KL, RPM, KKG, MM, RP, SC; **Investigation**: KL, RPM, KKG.; **Writing – Original Draft**, KKG.; **Writing –Review & Editing**: KL, RPM, RP, SC, MM, KKG and DY; **Data Curation:** MM, KKG,; **Formal Analysis:** KKG, MM, KL, RPM; **Software:** RPM, KKG, MM; **Visualization**: KKG, MM, RPM, ; **Funding Acquisition**, KL and RPM; **Resources:** KL and RPM; **Supervision**, KL, RPM

---

**Figure S1.**
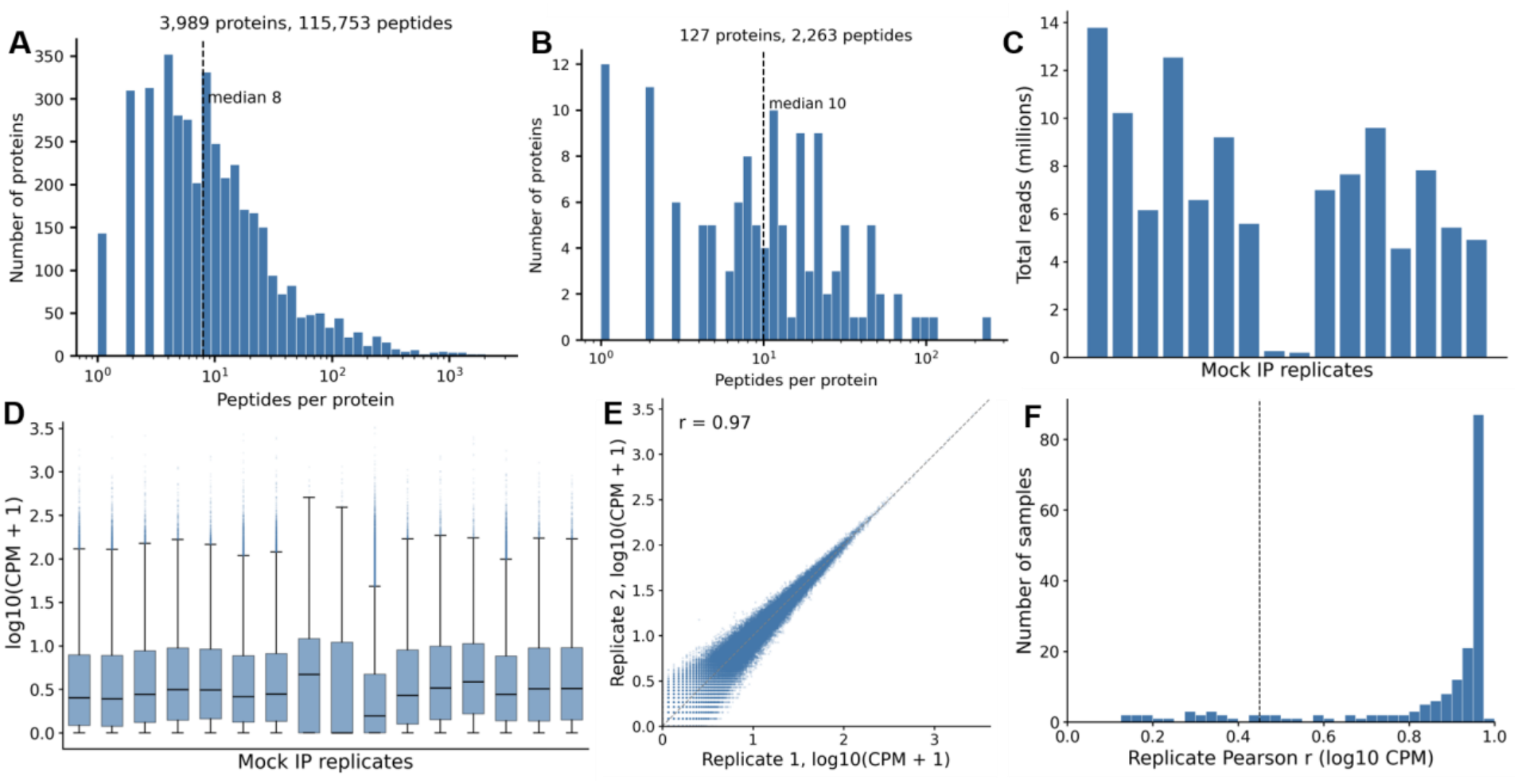
Technical quality control of VirScan PhIP-Seq data. (A) Distribution of the number of peptides per protein in the VirScan library (3,989 proteins; 115,753 peptides; median 8 peptides per protein). (B) Distribution of the number of peptides per protein for EBV (127 proteins; 2,263 peptides; median 10 peptides per protein). (C) Total sequencing reads for each mock immunoprecipitation replicate. (D) Distribution of normalized read counts (log₁₀(CPM + 1)) across mock immunoprecipitation replicates. (E) Peptide-level correlation between the two replicates of a representative sample (Pearson r = 0.97). (F) Distribution of replicate Pearson correlation coefficients (log₁₀ CPM) across all VirScan samples; the dashed line indicates the quality control inclusion threshold (r = 0.45).

**Figure S2.**
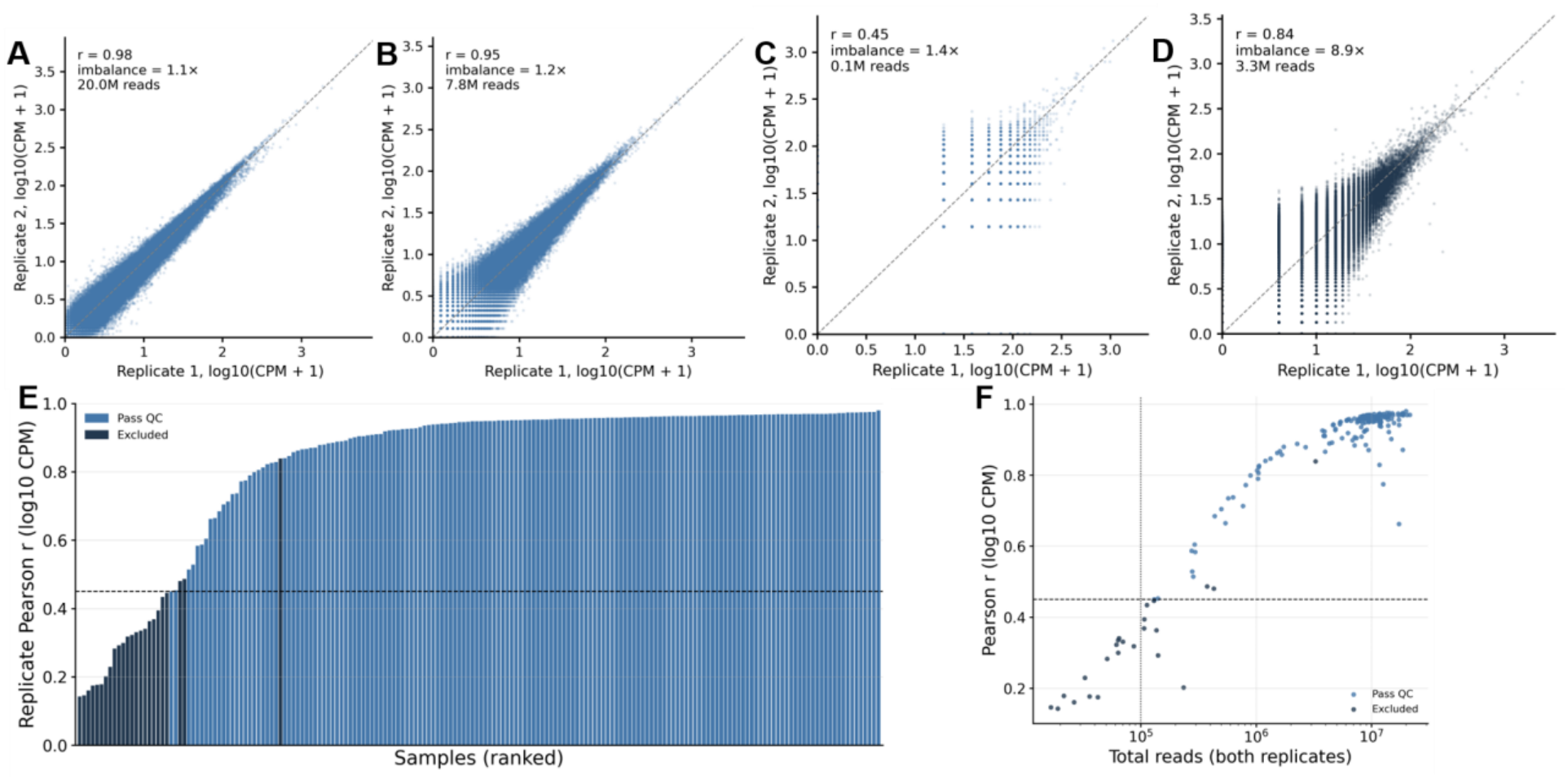
Validation of replicate quality control for VirScan. (A–D) Peptide-level correlation between replicates (log₁₀(CPM + 1)) for four representative samples spanning the range of sequencing depth and concordance: (A) High depth, high concordance (20.0M reads; r = 0.98; replicate imbalance 1.1-fold); (B) high concordance at intermediate depth (7.8M reads; r = 0.95; imbalance 1.2-fold); (C) low depth, low concordance (0.1M reads; r = 0.45; imbalance 1.4-fold); (D) high concordance with marked replicate depth imbalance (3.3M reads; r = 0.84; imbalance 8.9-fold). (E) Replicate Pearson correlation coefficients for all samples, ranked in ascending order and colored by quality control status (light blue, passed QC; dark blue, excluded). (F) Replicate Pearson correlation as a function of total sequencing depth (both replicates combined), colored by quality control status. Dashed lines in (E) and (F) indicate the replicate correlation threshold applied in quality control. Samples could be excluded on any of the quality control criteria (total reads, replicate correlation, or replicate imbalance), so excluded samples also appear above the correlation threshold in (E) and (F).

**Figure S3.**
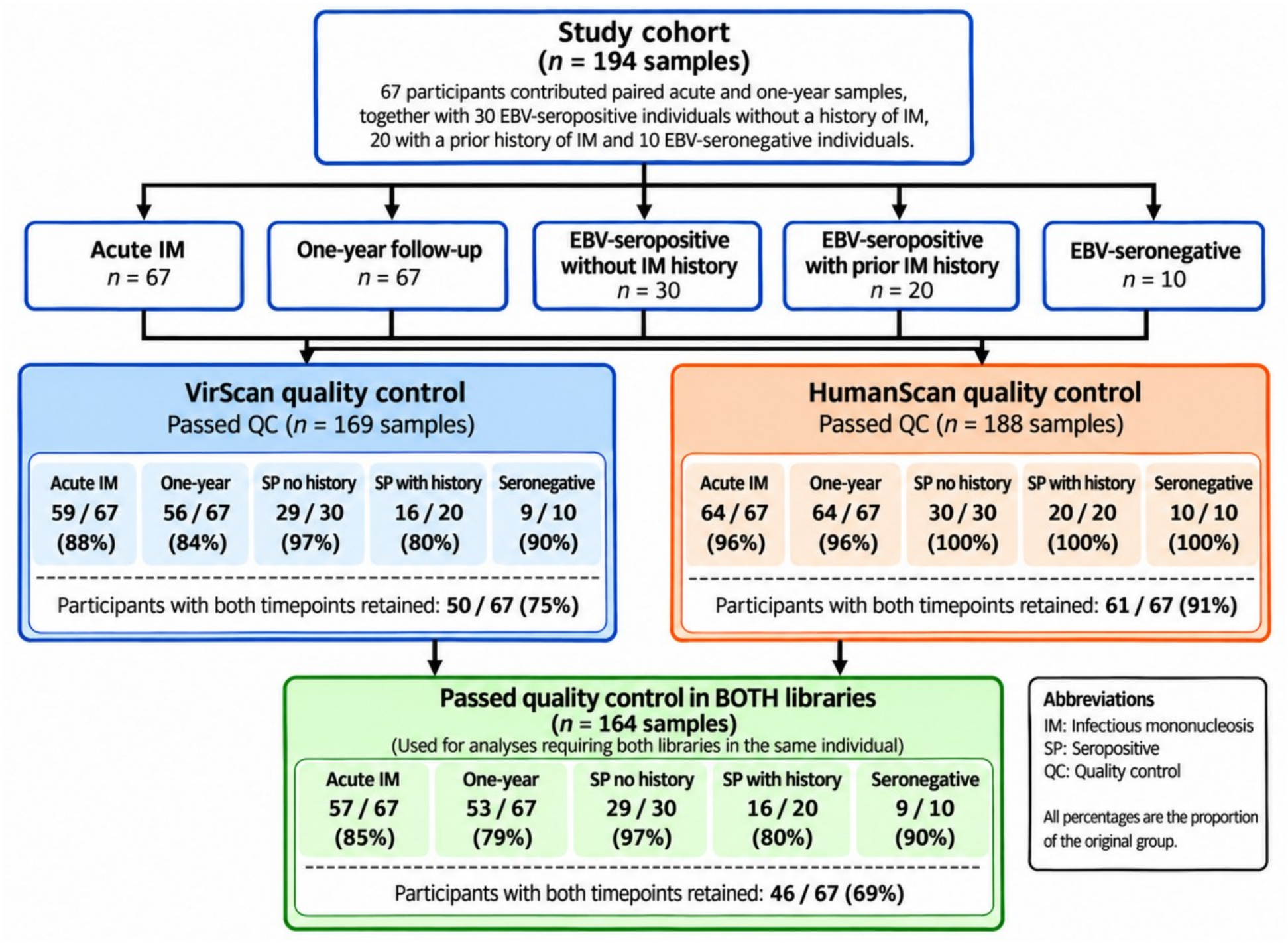
Study cohort and sample selection for downstream analyses. The study cohort comprised 194 samples: paired acute and one-year samples from 67 participants with infectious mononucleosis (IM), together with 30 EBV-seropositive individuals without a history of IM, 20 with a prior history of IM and 10 EBV-seronegative individuals. Samples were evaluated for quality control (QC) independently in the VirScan and HumanScan datasets. For VirScan, 169 samples passed QC (acute IM 59/67, 88%; one-year 56/67, 84%; SP without IM history 29/30, 97%; SP with IM history 16/20, 80%; seronegative 9/10, 90%), and 50 of 67 participants with IM had paired acute and one-year samples passing QC (75%). For HumanScan, 188 samples passed QC (acute IM 64/67, 96%; one-year 64/67, 96%; SP without IM history 30/30, 100%; SP with IM history 20/20, 100%; seronegative 10/10, 100%), and 61 of 67 participants had paired samples passing QC (91%). A total of 164 samples passed QC in both libraries (acute IM 57/67, 85%; one-year 53/67, 79%; SP without IM history 29/30, 97%; SP with IM history 16/20, 80%; seronegative 9/10, 90%), including 46 of 67 participants with paired samples (69%); these were used for analyses requiring both libraries in the same individual. Percentages indicate the proportion of the original group retained after QC.

**Figure S4.**
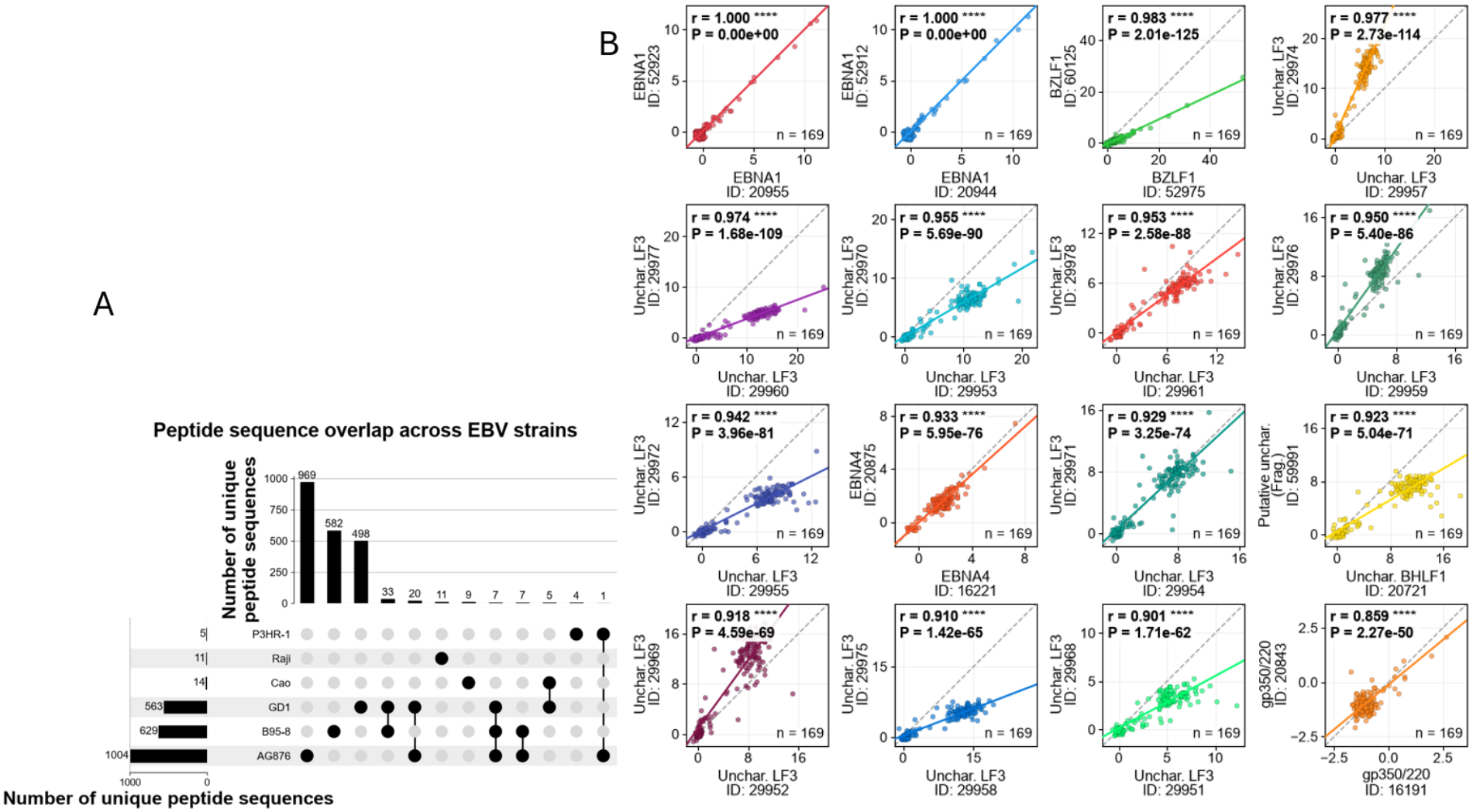
EBV strain representation and reproducibility of duplicate peptides in the VirScan library. (A) UpSet plot of peptide sharing across the six EBV strains represented in the VirScan library. The histogram at left shows the total number of peptides per strain (AG876, 1,004; B95-8, 629; GD1, 563; Cao, 14; Raji, 11; P3HR-1, 5), and the bars above show the size of each intersection, that is, the number of peptides shared by the combination of strains indicated by the filled dots below. Most peptides are exclusive to a single strain (AG876, 969; B95-8, 582; GD1, 498), and the largest multi-strain intersection comprises 33 peptides shared by B95-8 and GD1; seven peptides are shared by AG876, B95-8 and GD1. (B) Pairwise Z-score correlations for peptides present in duplicate within the library, computed across all QC passed samples (n = 169). Each panel shows one duplicate pair, with the Pearson correlation coefficient and p value indicated. Correlations were uniformly high, supporting the reproducibility of Z-scores for the same peptide sequence represented more than once in the library.

**Figure S5.**
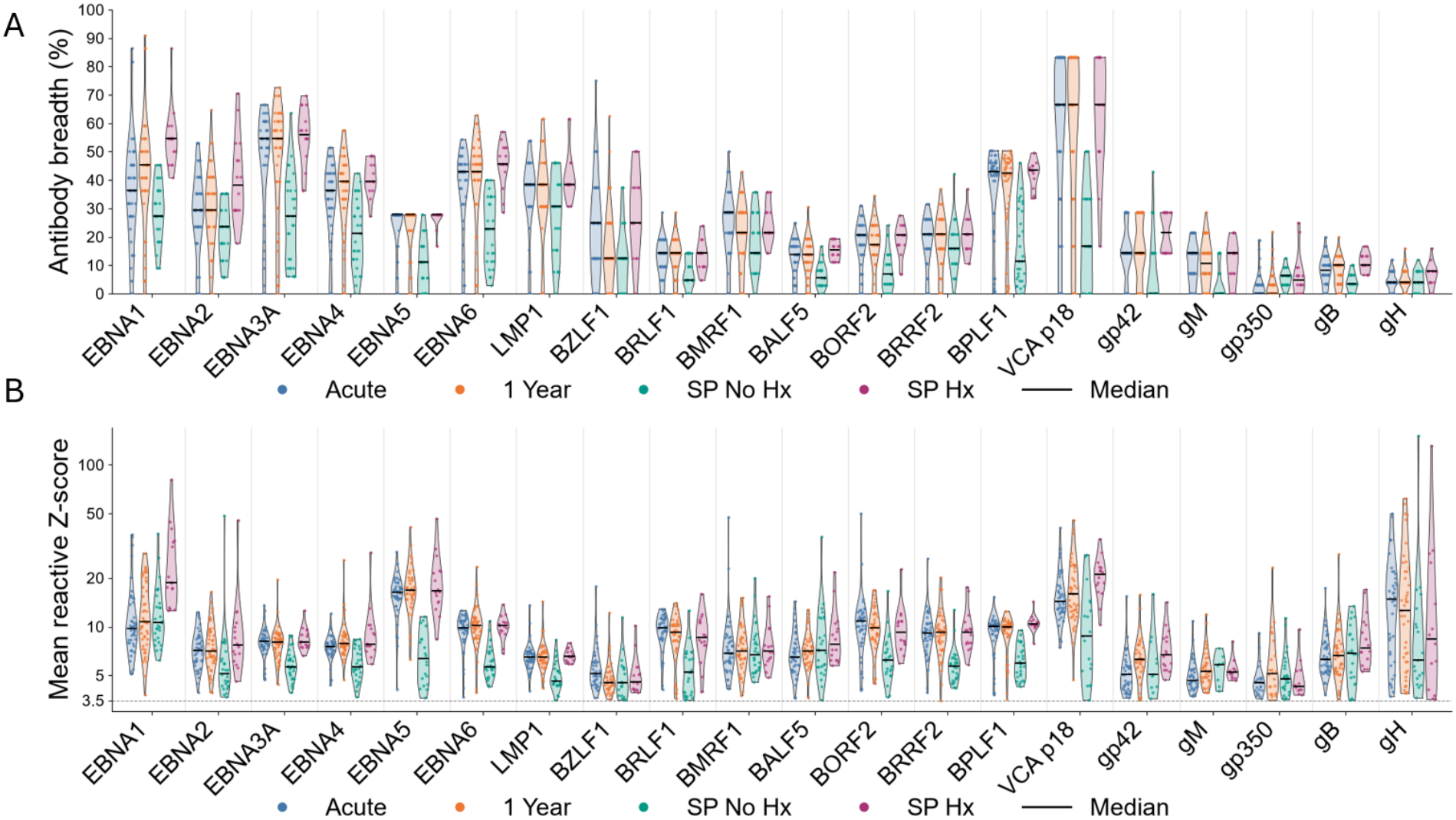
Protein-specific antibody breadth and magnitude across study groups. (A) Antibody breadth, expressed as the percentage of reactive peptide regions relative to the total expected number of overlapping 56-aa peptides based on full-length protein size and a 28-aa overlap. Peptides representing different EBV strains and protein fragments were mapped to corresponding reference protein regions. (B) Antibody magnitude, calculated by averaging the Z-scores of reactive peptide variants (Z ≥ 3.5) within each region, followed by averaging across all reactive regions within each protein. Breadth was calculated for all individuals, including those without detectable reactivity, whereas magnitude was calculated only for individuals with at least one reactive region. Twenty EBV proteins were displayed based on their biological relevance to the study. Violin plots show the distribution of individual antibody responses, with black horizontal lines indicating medians. Study groups include paired acute IM and one-year samples (n = 50 each) and EBV-seropositive individuals without (SP No Hx, n = 29) or with (SP Hx, n = 16) a history of IM. Magnitude is displayed on a logarithmic scale.

**Figure S6.**
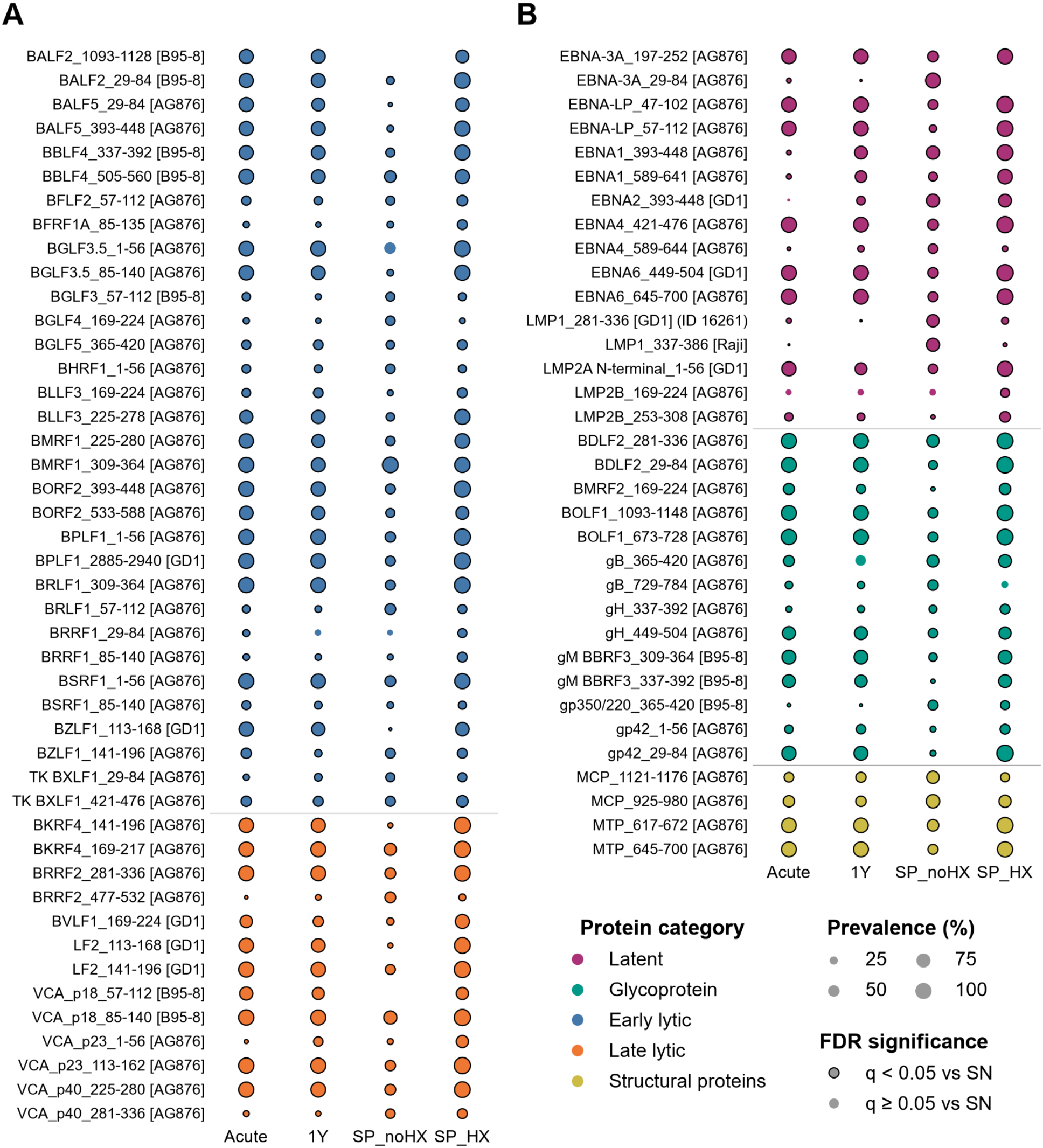
EBV peptide-specific antibody seroprevalence across study groups relative to seronegative controls. Bubble plots show antibody reactivity to peptides derived from (A) early and late lytic proteins and (B) latent proteins, glycoproteins, and structural proteins. Each row represents an EBV peptide identified by protein name, amino acid coordinates, and representative strain. Bubble area indicates the percentage of individuals with antibody reactivity, defined by a mean Z-score ≥ 3.5 across two technical replicates. Bubble color indicates the protein functional or lifecycle category. Antibody enrichment was compared against EBV-seronegative controls (SN, n = 9) using one-sided Mann–Whitney U tests, with Benjamini–Hochberg FDR correction across annotation-eligible peptide tests in all four comparisons. Peptides were filtered using a prevalence ≥ 30%, Cohen’s d ≥ 0.7, and q < 0.05 in at least one study group. A maximum of two peptides per protein was displayed, prioritizing qualifying responses in SP_noHX, followed by predefined target peptides and adjusted P-values. For peptide regions represented by multiple strains, the variant with the lowest adjusted P-value was retained. Black outlines indicate q < 0.05 relative to seronegative controls. For each displayed peptide, all nonzero prevalence values are shown irrespective of statistical significance. Study groups include acute IM (Acute, n = 59), one year post-IM (1Y, n = 56), and EBV-seropositive individuals without (SP_noHX, n = 29) or with (SP_HX, n = 16) a history of IM.

**Figure S7.**
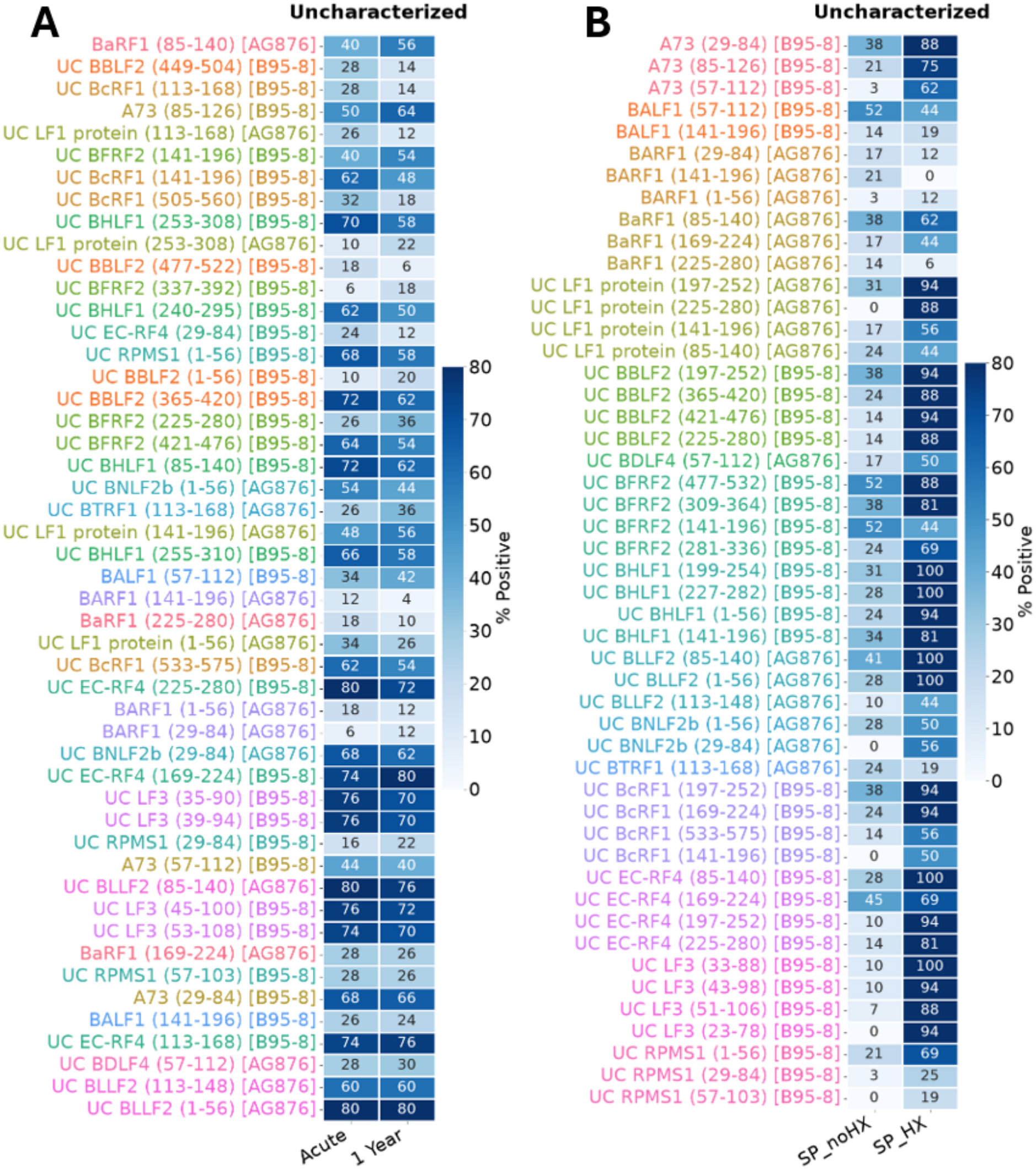
**Antibody reactivity to EBV peptides with undefined functional or lifecycle classification**. Heatmaps showing the prevalence of antibody reactivity to EBV peptides annotated as uncharacterized, showing peptides with a prevalence of at least 12% in at least one of the groups shown. Values indicate the percentage of individuals in each group with antibody reactivity to the indicated peptide. (A) Acute and 1 Year samples from 50 individuals with paired samples at both timepoints. (B) EBV-seropositive individuals with no history of infectious mononucleosis (SP No Hx, n = 29) and with a history of infectious mononucleosis (SP Hx, n = 16). Peptide labels are color-coded by source protein. The color scale represents antibody prevalence from 0 to 80%, with values above 80% displayed at maximum color intensity.. Annotated values indicate the percentage positive for each peptide. Bracketed labels indicate the representative EBV strain annotation for each peptide (AG876, B95-8, GD1, Raji, Cao, or P3HR-1).

**Figure S8.**
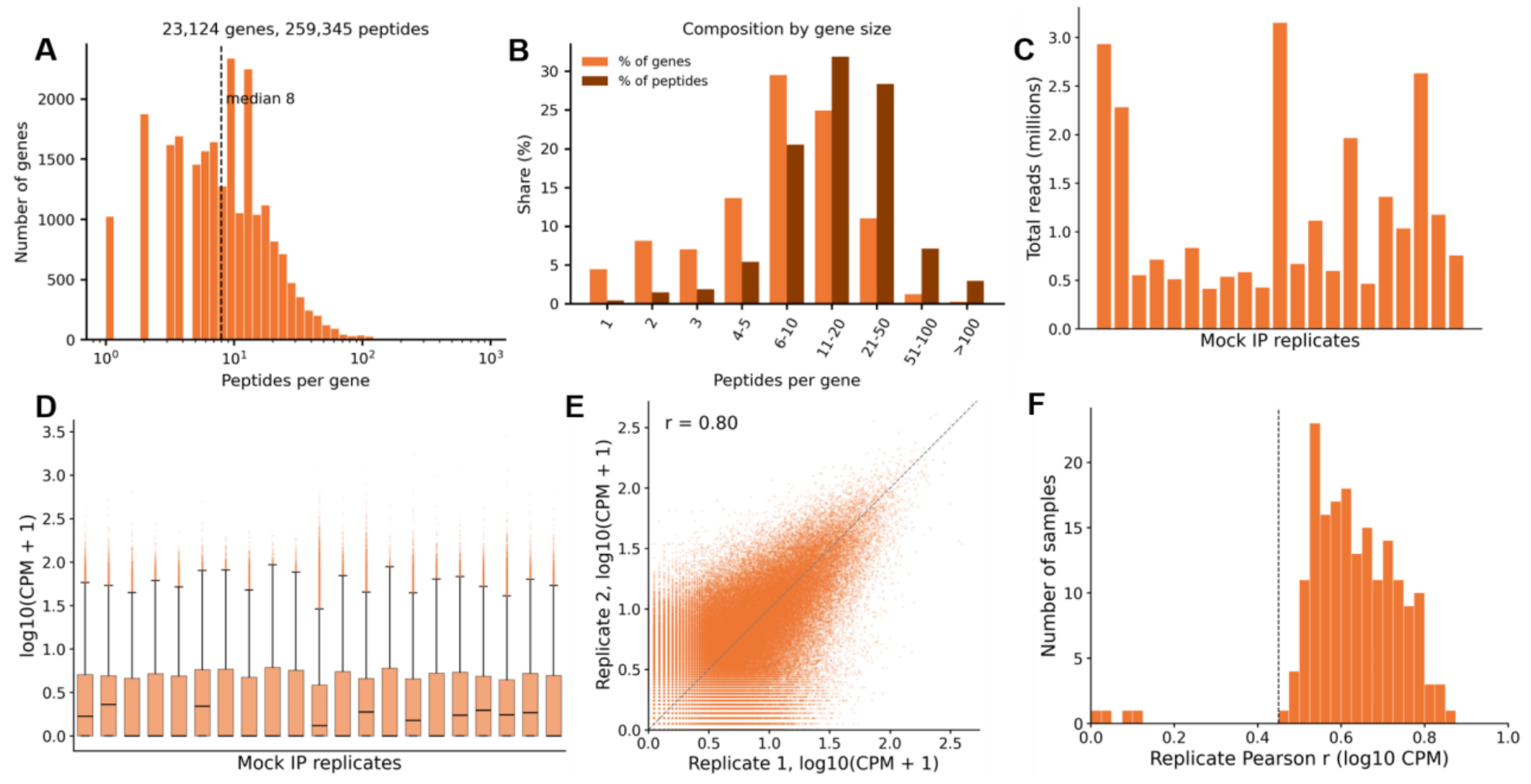
Technical quality control of HumanScan PhIP-Seq data. (A) Distribution of the number of peptides per gene across the HumanScan library, comprising 23,124 genes and 259,345 peptides. The dashed line indicates the median of 8 peptides per gene. (B) Composition of the library by gene size, showing the percentage of genes and the percentage of peptides in each peptides-per-gene category. (C) Total reads for each mock immunoprecipitation replicate. (D) Distribution of normalized counts, as log10(CPM + 1), across mock immunoprecipitation replicates. (E) Peptide-level correlation between replicates for a representative sample (Pearson r = 0.80). (F) Distribution of replicate Pearson correlation coefficients, calculated on log10 CPM, across HumanScan samples. The dashed line indicates the replicate correlation threshold of r = 0.45.

**Figure S9.**
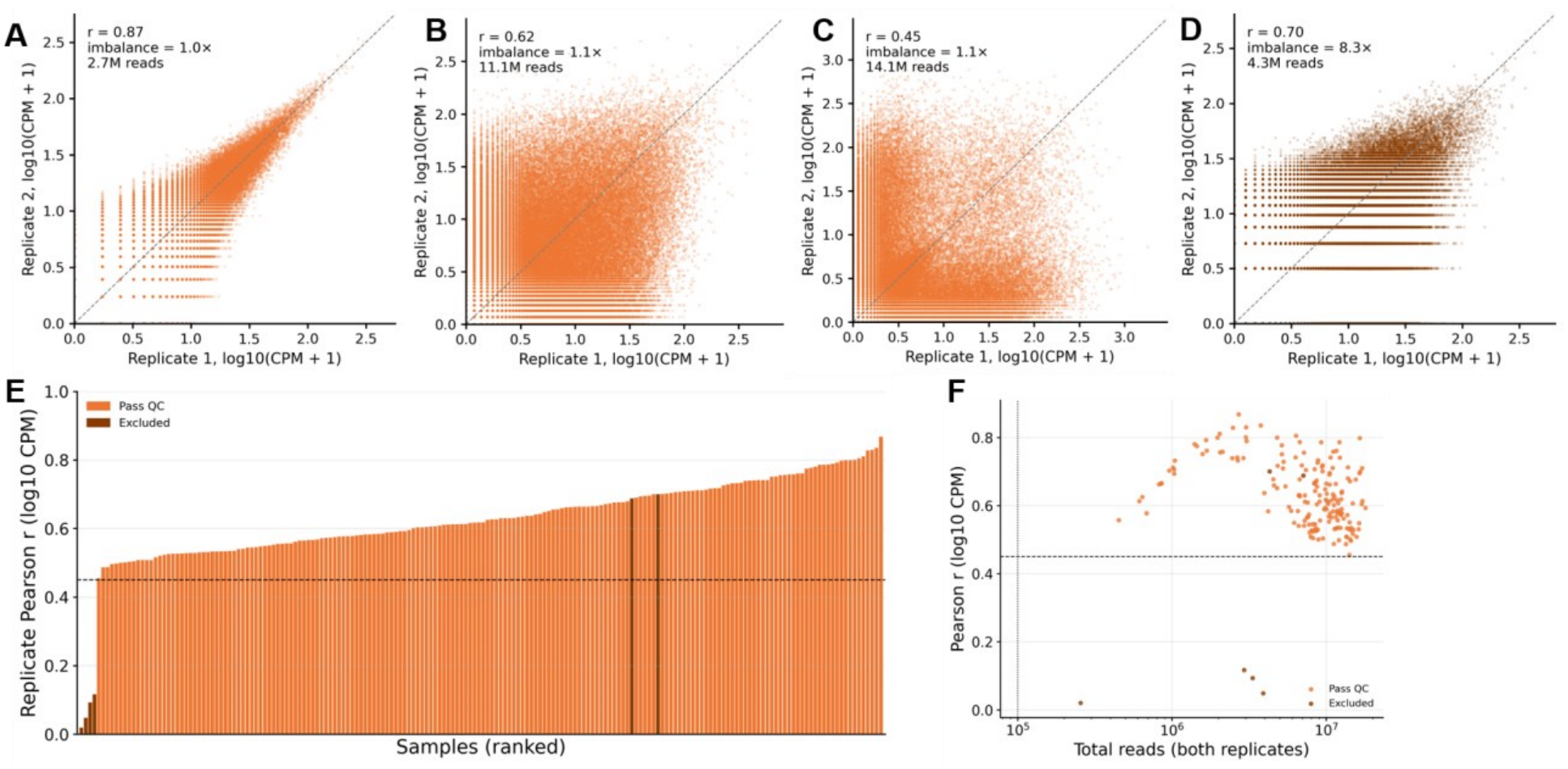
Threshold selection for HumanScan PhIP-Seq. (A–D) Replicate concordance for four representative samples, shown as log10(CPM + 1) in replicate 1 versus replicate 2. The dashed line indicates identity, and each panel reports the replicate Pearson correlation, the depth imbalance between replicates, and the total reads. (A) 2.7 million reads, r = 0.87, imbalance 1.0×. (B) 11.1 million reads, r = 0.62, imbalance 1.1×. (C) 14.1 million reads, r = 0.45, imbalance 1.1×. (D) 4.3 million reads, r = 0.70, imbalance 8.3×, a sample excluded on replicate depth imbalance despite acceptable replicate correlation. (E) Replicate Pearson correlation for each sample, ranked in ascending order and colored by quality control status. The dashed line indicates the replicate correlation threshold of r = 0.45. (F) Replicate Pearson correlation against total reads for both replicates, colored by quality control status, with the dashed line at the same threshold. Samples could be excluded on any quality control criterion, so excluded samples also appear above the correlation threshold in (E) and (F)

**Figure S10.**
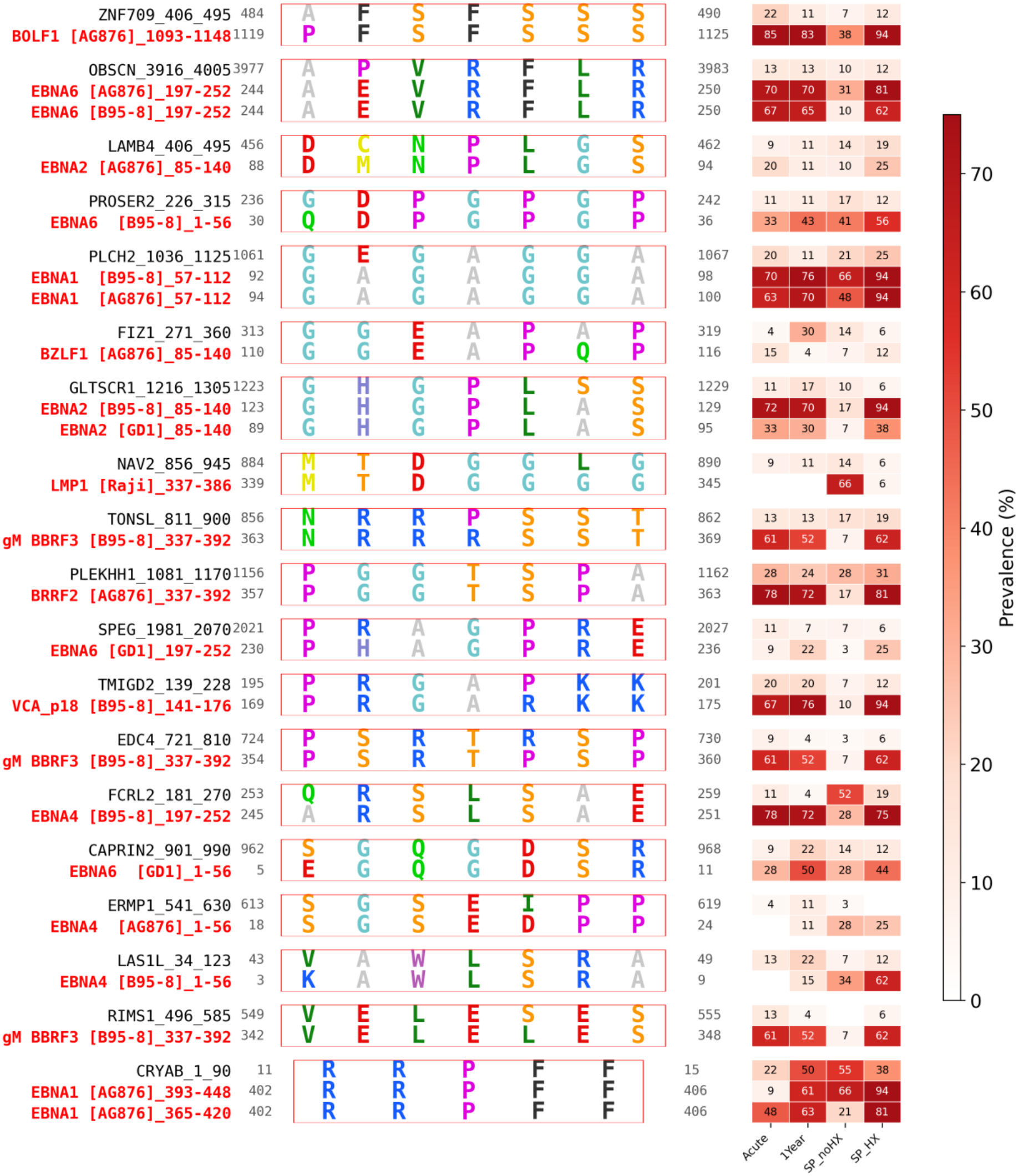
Candidate EBV–human motif matches and their prevalence across groups. Shared linear motifs between human and EBV peptides, shown as one block per motif. Within each block, the human peptide is listed first, with the matching EBV peptide or peptides below it. The aligned letters show the shared seven-residue motifs, colored by amino acid, with each EBV peptide matching the human peptide at every position or differing at a single position. The previously characterized five-residue RRPFF motif shared by EBNA1 and CRYAB was included as an exception. The numbers on either side of the motif give its start and end positions. Peptide labels follow the format gene/protein_start_end. The heatmaps at right show the percentage of individuals with antibody reactivity to each peptide in Acute (n = 46), 1 Year (n = 46), EBV-seropositive individuals with no history of infectious mononucleosis (SP No Hx, n = 29), and EBV-seropositive individuals with a history of infectious mononucleosis (SP Hx, n = 16). Rows correspond to the peptides in the adjacent block and are shown in the same order, values are printed in each cell, and shading follows the color bar. Bracketed labels indicate the representative EBV strain annotation for each peptide (AG876, B95-8, GD1, Raji, Cao, or P3HR-1).

## References

1 Luzuriaga, K. & Sullivan, J. L. Infectious mononucleosis. N Engl J Med 362, 1993–2000 (2010). 10.1056/NEJMcp1001116

2 Ascherio, A. et al. Epstein-Barr virus antibodies and risk of multiple sclerosis: a prospective study. JAMA 286, 3083–3088 (2001). 10.1001/jama.286.24.3083

3 Beal, E. Relapses in multiple sclerosis are associated with influenza A and Epstein–Barr infections. Nature Reviews Neurology 7, 128–128 (2011). 10.1038/nrneurol.2011.10

4 Behrens, M. et al. Proinflammatory Epstein-Barr Virus Antibody Functions Track with Disease Activity in Multiple Sclerosis. Ann Neurol (2026). 10.1002/ana.78285

5 Bjornevik, K. et al. Longitudinal analysis reveals high prevalence of Epstein-Barr virus associated with multiple sclerosis. Science 375, 296–301 (2022). 10.1126/science.abj8222

6 Chen, C. J. et al. High prevalence of immunoglobulin A antibody against Epstein-Barr virus capsid antigen in adult patients with lupus with disease flare: case control studies. J Rheumatol 32, 44–47 (2005).

7 Munroe, M. E. et al. Epstein-Barr Functional Mimicry: Pathogenicity of Oncogenic Latent Membrane Protein-1 in Systemic Lupus Erythematosus and Autoimmunity. Frontiers in Immunology 11 (2021). 10.3389/fimmu.2020.606936

8 Younis, S. et al. Epstein-Barr virus reprograms autoreactive B cells as antigen-presenting cells in systemic lupus erythematosus. Science Translational Medicine 17 (2025). 10.1126/scitranslmed.ady0210

9 ElAbd, H. et al. T and B cell responses against Epstein-Barr virus in primary sclerosing cholangitis. Nat Med 31, 2306–2316 (2025). 10.1038/s41591-025-03692-w

10 Montalban, X. et al. Ocrelizumab versus Placebo in Primary Progressive Multiple Sclerosis. N Engl J Med 376, 209–220 (2017). 10.1056/NEJMoa1606468

11 Li, R., Patterson, K. R. & Bar-Or, A. Reassessing B cell contributions in multiple sclerosis. Nat Immunol 19, 696–707 (2018). 10.1038/s41590-018-0135-x

12 Lanz, T. V. et al. Clonally expanded B cells in multiple sclerosis bind EBV EBNA1 and GlialCAM. Nature 603, 321–327 (2022). 10.1038/s41586-022-04432-7

13 Tengvall, K. et al. Molecular mimicry between Anoctamin 2 and Epstein-Barr virus nuclear antigen 1 associates with multiple sclerosis risk. Proc Natl Acad Sci U S A 116, 16955–16960 (2019). 10.1073/pnas.1902623116

14 Thomas, O. G. et al. Cross-reactive EBNA1 immunity targets alpha-crystallin B and is associated with multiple sclerosis. Sci Adv 9, eadg3032 (2023). 10.1126/sciadv.adg3032

15 Vietzen, H. et al. Early identification of individuals at risk for multiple sclerosis by quantification of EBNA-1381-452-specific antibody titers. Nature Communications 16 (2025). 10.1038/s41467-025-61751-9

16 Hedstrom, A. K. et al. High Levels of Epstein-Barr Virus Nuclear Antigen-1-Specific Antibodies and Infectious Mononucleosis Act Both Independently and Synergistically to Increase Multiple Sclerosis Risk. Front Neurol 10, 1368 (2019). 10.3389/fneur.2019.01368

17 Zamecnik, C. R. et al. An autoantibody signature predictive for multiple sclerosis. Nat Med 30, 1300–1308 (2024). 10.1038/s41591-024-02938-3

18 Thomas, O. G. et al. Anoctamin-2-specific T cells link Epstein-Barr virus to multiple sclerosis. Cell 189, 585–602 e538 (2026). 10.1016/j.cell.2025.12.032

19 Ganta, K. K. et al. Acute infectious mononucleosis generates persistent, functional EBNA-1 antibodies with high cross-reactivity to alpha-crystalline beta. Cell Rep 44, 115709 (2025). 10.1016/j.celrep.2025.115709

20 Xu, G. J. et al. Viral immunology. Comprehensive serological profiling of human populations using a synthetic human virome. Science 348, aaa0698 (2015). 10.1126/science.aaa0698

21 Larman, H. B. et al. Autoantigen discovery with a synthetic human peptidome. Nat Biotechnol 29, 535–541 (2011). 10.1038/nbt.1856

22 Xu, G. J. et al. Systematic autoantigen analysis identifies a distinct subtype of scleroderma with coincident cancer. Proceedings of the National Academy of Sciences 113, E7526– E7534 (2016). 10.1073/pnas.1615990113

23 Cortese, M. et al. Serologic Response to the Epstein-Barr Virus Peptidome and the Risk for Multiple Sclerosis. JAMA Neurology 81, 515 (2024). 10.1001/jamaneurol.2024.0272

24 Mina, M. J. et al. Measles virus infection diminishes preexisting antibodies that offer protection from other pathogens. Science 366, 599–606 (2019). 10.1126/science.aay6485

25 Shrock, E. L., Shrock, C. L. & Elledge, S. J. VirScan: High-throughput Profiling of Antiviral Antibody Epitopes. Bio Protoc 12 (2022). 10.21769/BioProtoc.4464

26 Roman-Melendez, G. D. et al. Citrullination of a phage-displayed human peptidome library reveals the fine specificities of rheumatoid arthritis-associated autoantibodies. EBioMedicine 71, 103506 (2021). 10.1016/j.ebiom.2021.103506

27 Román-Meléndez, G. D., Venkataraman, T., Monaco, D. R. & Larman, H. B. Protease Activity Profiling via Programmable Phage Display of Comprehensive Proteome-Scale Peptide Libraries. Cell Systems 11, 375–381.e374 (2020). 10.1016/j.cels.2020.08.013

28 Maguire, C. et al. Molecular mimicry as a mechanism of viral immune evasion and autoimmunity. Nat Commun 15, 9403 (2024). 10.1038/s41467-024-53658-8

29 Goldacre, R. Risk of multiple sclerosis in individuals with infectious mononucleosis: a national population-based cohort study using hospital records in England, 2003-2023. Mult Scler 30, 489–495 (2024). 10.1177/13524585241237707

30 Levin, L. I., Munger, K. L., O’Reilly, E. J., Falk, K. I. & Ascherio, A. Primary infection with the Epstein-Barr virus and risk of multiple sclerosis. Ann Neurol 67, 824–830 (2010). 10.1002/ana.21978

31 Vasilenko, N. et al. In-depth analysis of serum antibodies against Epstein-Barr virus lifecycle proteins, and EBNA1, ANO2, GlialCAM and CRYAB peptides in patients with multiple sclerosis. Front Immunol 15, 1487523 (2024). 10.3389/fimmu.2024.1487523

32 Vietzen, H. et al. Impaired control of autoimmunity increases pediatric multiple sclerosis risk in EBNA-1-seropositives and -seronegatives. Proc Natl Acad Sci U S A 123, e2607529123 (2026). 10.1073/pnas.2607529123

33 Karsten, C. B. et al. Evolution of functional antibodies following acute Epstein-Barr virus infection. PLoS Pathog 18, e1010738 (2022). 10.1371/journal.ppat.1010738

34 De Paschale, M. & Clerici, P. Serological diagnosis of Epstein-Barr virus infection: Problems and solutions. World J Virol 1, 31–43 (2012). 10.5501/wjv.v1.i1.31

35 Hislop, A. D., Annels, N. E., Gudgeon, N. H., Leese, A. M. & Rickinson, A. B. Epitope-specific Evolution of Human CD8 + T Cell Responses from Primary to Persistent Phases of Epstein-Barr Virus Infection. The Journal of Experimental Medicine 195, 893–905 (2002). 10.1084/jem.20011692

36 Klutts, J. S., Ford, B. A., Perez, N. R. & Gronowski, A. M. Evidence-based approach for interpretation of Epstein-Barr virus serological patterns. J Clin Microbiol 47, 3204–3210 (2009). 10.1128/JCM.00164-09

37 Eymard, E. D. et al. Humoral response against Epstein-Barr virus follows a strain-specific and HIV-driven pattern. J Virol, e0104326 (2026). 10.1128/jvi.01043-26

38. Balfour, H. H., Jr., et al. Behavioral, virologic, and immunologic factors associated with acquisition and severity of primary Epstein-Barr virus infection in university students. J Infect Dis 207, 80–88 (2013). 10.1093/infdis/jis646

39 Biggar, R. J. et al. Primary Epstein-Barr virus infections in African infants. II. Clinical and serological observations during seroconversion. Int J Cancer 22, 244–250 (1978). 10.1002/ijc.2910220305

40 Fleisher, G., Henle, W., Henle, G., Lennette, E. T. & Biggar, R. J. Primary infection with Epstein-Barr virus in infants in the United States: clinical and serologic observations. J Infect Dis 139, 553–558 (1979). 10.1093/infdis/139.5.553

41 Catalina, M. D., Sullivan, J. L., Brody, R. M. & Luzuriaga, K. Phenotypic and functional heterogeneity of EBV epitope-specific CD8+ T cells. J Immunol 168, 4184–4191 (2002). 10.4049/jimmunol.168.8.4184

42 Precopio, M. L., Sullivan, J. L., Willard, C., Somasundaran, M. & Luzuriaga, K. Differential kinetics and specificity of EBV-specific CD4+ and CD8+ T cells during primary infection. J Immunol 170, 2590–2598 (2003). 10.4049/jimmunol.170.5.2590

43 Gil, A. et al. Epstein-Barr Virus Epitope-Major Histocompatibility Complex Interaction Combined with Convergent Recombination Drives Selection of Diverse T Cell Receptor alpha and beta Repertoires. mBio 11 (2020). 10.1128/mBio.00250-20

44 Apcher, S., Daskalogianni, C., Manoury, B. & Fahraeus, R. Epstein Barr virus-encoded EBNA1 interference with MHC class I antigen presentation reveals a close correlation between mRNA translation initiation and antigen presentation. PLoS Pathog 6, e1001151 (2010). 10.1371/journal.ppat.1001151

45 Hess, R. D. Routine Epstein-Barr virus diagnostics from the laboratory perspective: still challenging after 35 years. J Clin Microbiol 42, 3381–3387 (2004). 10.1128/JCM.42.8.3381-3387.2004

46 Yu, Y. et al. Epitope-resolved Epstein-Barr virus antibody mapping identifies disease-stratifying signatures in nasopharyngeal carcinoma. Nature Communications (2026). 10.1038/s41467-026-78818-w

47 Thomas, O. G. et al. Heightened Epstein-Barr virus immunity and potential cross-reactivities in multiple sclerosis. PLoS Pathog 20, e1012177 (2024). 10.1371/journal.ppat.1012177

48 Sun, L., Bittner, M. A. & Holz, R. W. Rim, a component of the presynaptic active zone and modulator of exocytosis, binds 14-3-3 through its N terminus. J Biol Chem 278, 38301– 38309 (2003). 10.1074/jbc.M212801200

49 McCutcheon, K. M. et al. Development of a Diagnostic Autoantibody Assay to a Consensus Motif for the Risk Prediction of Epstein-Barr Virus-Related Multiple Sclerosis. Neurol Neuroimmunol Neuroinflamm 13, e200551 (2026). 10.1212/NXI.0000000000200551

50 Ruprecht, K. et al. Multiple sclerosis: the elevated antibody response to Epstein-Barr virus primarily targets, but is not confined to, the glycine-alanine repeat of Epstein-Barr nuclear antigen-1. J Neuroimmunol 272, 56–61 (2014). 10.1016/j.jneuroim.2014.04.005

51 Cepok, S. et al. Identification of Epstein-Barr virus proteins as putative targets of the immune response in multiple sclerosis. J Clin Invest 115, 1352–1360 (2005). 10.1172/JCI23661

52 Lindsey, J. W. Antibodies to the Epstein-Barr virus proteins BFRF3 and BRRF2 cross-react with human proteins. J Neuroimmunol 310, 131–134 (2017). 10.1016/j.jneuroim.2017.07.013

53 Hoheisel, F. et al. Exploratory study on autoantibodies to arginine-rich human peptides mimicking Epstein-Barr virus in women with post-COVID and myalgic encephalomyelitis/chronic fatigue syndrome. Front Immunol 16, 1650948 (2025). 10.3389/fimmu.2025.1650948

54 Sepulveda, N. et al. Revisiting IgG Antibody Reactivity to Epstein-Barr Virus in Myalgic Encephalomyelitis/Chronic Fatigue Syndrome and Its Potential Application to Disease Diagnosis. Front Med (Lausanne) 9, 921101 (2022). 10.3389/fmed.2022.921101

55 Li, H. L. et al. Evaluation of serum Epstein-Barr virus envelope glycoproteins antibodies and their association with systemic autoimmune diseases. J Med Virol 96, e29595 (2024). 10.1002/jmv.29595

56 Wang, Z. et al. Antibodies from Multiple Sclerosis Brain Identified Epstein-Barr Virus Nuclear Antigen 1 & 2 Epitopes which Are Recognized by Oligoclonal Bands. J Neuroimmune Pharmacol 16, 567–580 (2021). 10.1007/s11481-020-09948-1

